# Graph-Residual: Controlled Relational Adaptation of Protein Language Model Embeddings with Heterogeneous Biological Context

**DOI:** 10.64898/2026.12.06.771805

**Authors:** Hengjia Zhang, Yi He, Zitong Liu, Chunyan Yang, Tianchi Lu

## Abstract

Pretrained protein language models (PLMs) capture sequence-derived regularities but do not directly encode heterogeneous biological relationships. Here we introduce **Graph-Residual**, a controlled relational adaptation framework that adds graph-derived context to pretrained protein representations through a bounded residual while retaining the sequence representation as the base. We evaluated ESM-2 and AMPLIFY-120M across variant-effect, protein-function and relational benchmarks with matched splits and candidate pools. In the ESM-2 experiments, Graph-Residual improved disease-associated variant-effect classification, mutation-centred retrieval, disease-similarity retrieval and held-out protein–protein interaction retrieval. On AMPLIFY-120M, the clearest gains appeared in strict pairwise interaction discrimination, competitive partner ranking and top-ranked network recovery. The adapted representation remained closely aligned with the sequence space while selectively remodelling local relational structure, with a median per-protein cosine similarity of 0.8534 and the highest point estimates in the strict R1, R2 and H3 relational settings. Direct KG controls, Reactome pathway hierarchy retrieval and disease-conditioned PPI prioritization extended the evaluation to complementary relational settings. A broader downstream evidence layer further connected the same residual interface to seven-candidate PPI retrieval, a matched ClinVar extension, Reactome pathway membership and Open Targets protein–disease association prediction, with task-specific improvements over the strongest available non-Graph-Residual comparator in each setting. Together, the results show how an embedding-level residual can match heterogeneous biological context to relational prediction tasks.

## 1 Introduction

Protein sequences encode important determinants of protein structure and function, while the biological consequences of proteins and their variants also depend on the systems in which they operate. Genetic variants can alter protein structure and functional state; proteins act through molecular interactions and biological pathways; and these events can be associated with disease phenotypes. Two amino acid variants with similar local sequence contexts may therefore have different effects in proteins with different functional or disease-related contexts. Proteins with similar sequence-derived features may also have different interaction partners and disease roles. A useful protein representation must therefore preserve intrinsic sequence properties while making the relationships among variants, proteins, diseases and biological processes available for downstream analysis.

Protein language models (PLMs) provide a strong starting point for this goal. Self-supervised pretraining on large sequence collections allows models such as ESM-2 to learn high-dimensional embeddings that capture evolutionary, structural and functional regularities and transfer to many downstream tasks. Other sequence-only models, including ProtTrans and ProtT5, provide complementary pretrained representations [1, 2, 3, 4, 5, 6, 7, 8, 9, 10, 11, 12, 13]. These embeddings support variant-effect prediction, protein-function prediction and molecular-interaction analysis. Their sequence-based training, however, does not explicitly encode the diseases associated with a variant, the molecular entities that interact with a protein, or the biological processes that provide functional context. A PLM can represent an amino acid substitution and its surrounding sequence, but it does not directly identify the disease or molecular relationships involved. Recent studies have augmented protein representations with structural information, functional annotations, ontologies and interaction knowledge, showing that information beyond sequence provides complementary signals [14, 15, 16, 17, 18, 19, 20, 21, 22, 23, 24]. The central representation problem is to add heterogeneous relationships across biological levels while keeping the sequence prior learned during pretraining.

Here we introduce **Graph-Residual**, a relational adaptation framework that integrates heterogeneous biological graph context into pretrained protein embeddings. Diseases, mutations, proteins, post-translational modifications and biological pathways are organised into one graph linking molecular events, biological processes and disease phenotypes. Graph-Residual keeps the pretrained PLM embedding as the base and adds graph-derived information through a controlled residual. This produces **relation-aware protein embeddings** that retain substantial sequence-derived structure while incorporating external biological context. Because the adaptation acts at the embedding level, the same interface can be paired with different pretrained protein models. The current inference scope is defined over proteins with precomputed node-level graph representations.

The resulting interface supports task-level extrapolation: sequence-cluster-separated queries can use observed relational context around their protein representations to prioritise interaction partners under a fixed evaluation protocol. The neighbourhood-generated extension further tests this principle by constructing relational context from sequence features and observed interaction neighbourhoods for newly introduced query proteins.

Using ESM-2, we evaluated Graph-Residual under a stringent protein-group split. The mean AUROC for disease-associated variant classification increased from **0.9032** with ESM-2 to **0.9173** with Graph-Residual, and AUPRC increased from **0.9030** to **0.9151**. The adapted representation also improved selected mutation-associated, disease-similarity and held-out protein–protein interaction retrieval tasks under their matched evaluation protocols. These results connect the same adapted representation to both classification and relational ranking.

We also applied Graph-Residual to the independent AMPLIFY protein language model [25, 26, 27, 28, 29, 30, 31, 13]. Across local relation discrimination, competitive partner retrieval, disease-conditioned prioritization and network-scale relation recovery, Graph-Residual provided its clearest gains when the task required the model to recover or prioritize graph-defined relationships. Graph-Residual led the strict pairwise and competitive partner retrieval comparisons and concentrated curated relations near the top of the network-completion ranking. Global analyses measured correspondence and relation-associated remodelling; local analyses measured neighbourhood enrichment, held-out partner ranking and query-level variation; and scaling analyses tested candidate competition and network-evaluation scope. Together, these experiments show that **controlled residual adaptation provides a representation-level interface between sequence-trained protein language models and heterogeneous biological context**, with relation–task alignment determining where the interface delivers its clearest utility.

The Supplementary Information follows the same evidence path. Sections S1–S2 cover data provenance, implementation and computational complexity; Sections S3–S6 define the task interfaces, evaluation audits, statistical protocols and complete internal results; Sections S7–S9 report representation and task-aligned relational analyses; Sections S10–S11 index the reproducibility assets; and Section S12 records graph coverage and inference scope.

## 2 Results

### 2.1 Graph-Residual adds heterogeneous biological context without replacing the sequence representation

Protein language models encode intrinsic sequence information, whereas many properties of proteins and variants depend on relationships outside the sequence. Graph-Residual adds this context while keeping the pretrained sequence representation as the base (Fig. 1a).

**Figure 1:**
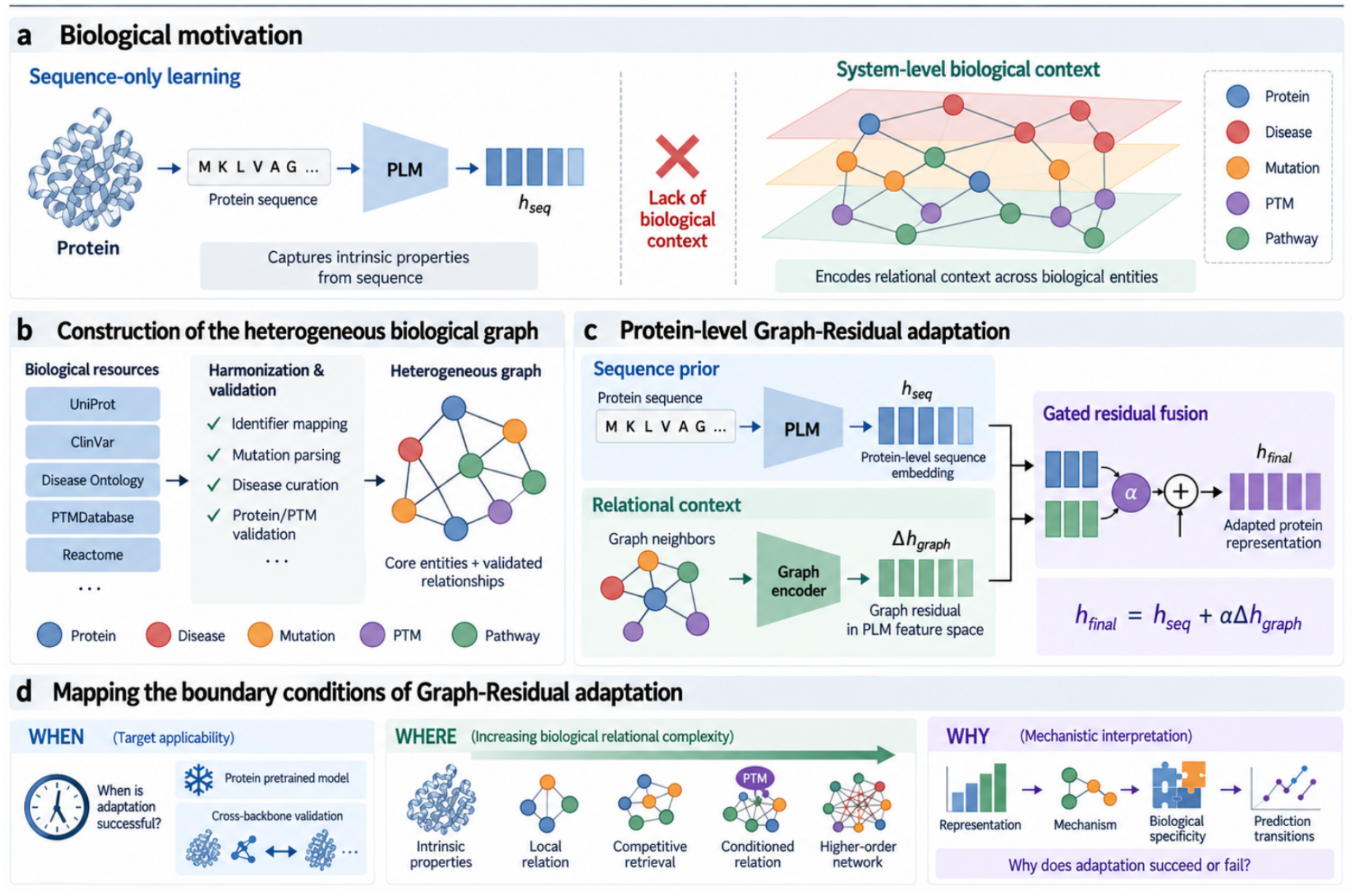
Overview of Graph-Residual for relational adaptation of pretrained protein embeddings. **a,** Protein language models encode intrinsic sequence information, whereas many biological properties additionally depend on relationships beyond sequence. **b,** Heterogeneous biological context is represented by a graph connecting diseases, mutations, proteins, post-translational modifications and biological pathways. **c,** Graph-Residual retains the pretrained sequence embedding as the representational foundation and introduces graph-derived relational information as a controlled residual, producing a relation-aware protein embedding. **d,** The embedding-level adaptation is applied to independently pretrained protein language model backbones, including ESM-2 and AMPLIFY-120M. **e,** Relation-aware embeddings are evaluated under matched relational protocols for biological utility, task-dependent utility and organisation of the embedding space.

We represented the external context with a heterogeneous biological graph (Fig. 1b). The graph connects diseases, mutations, proteins, post-translational modifications and biological pathways and contains 19,019 disease nodes, 1,055,821 mutation nodes, 14,231 protein nodes, 166,288 post-translational modification nodes and 2,791 pathway nodes. The relation types place proteins and variants in a network of molecular events, biological processes and disease associations.

Graph-Residual assigns sequence and relational information distinct roles (Fig. 1c). The pretrained protein language model embedding remains the base representation. Graph information is projected into this space and added as a controlled residual. The resulting **relation-aware protein embedding** retains sequence-derived information and adds biological context in a compatible representation space.

The embedding-level formulation leaves the internal architecture of each protein language model unchanged. We implemented it with two independently pretrained sequence backbones, ESM-2 and AMPLIFY-120M (Fig. 1d), allowing the relational interface to be tested across backbone families.

We evaluated the resulting representations at several scales (Fig. 1e). The analyses measured biological utility under matched relational protocols, task-dependent performance, and changes in global geometry and local neighbourhoods. This design links observed task outcomes to the way Graph-Residual reorganises the representation space.

### 2.2 Controlled residual adaptation preserves global sequence structure and supports selected relational tasks

Across the shared 14,231-protein universe, Graph-Residual representations remained closely aligned with their sequence-derived counterparts, with a median per-protein cosine similarity of **0.8534**. Global pairwise relationships also remained strongly correlated, while local neighbourhoods were selectively reorganised (Fig. 2a). This combination is consistent with a residual representation that adds context while retaining the sequence prior.

**Figure 2:**
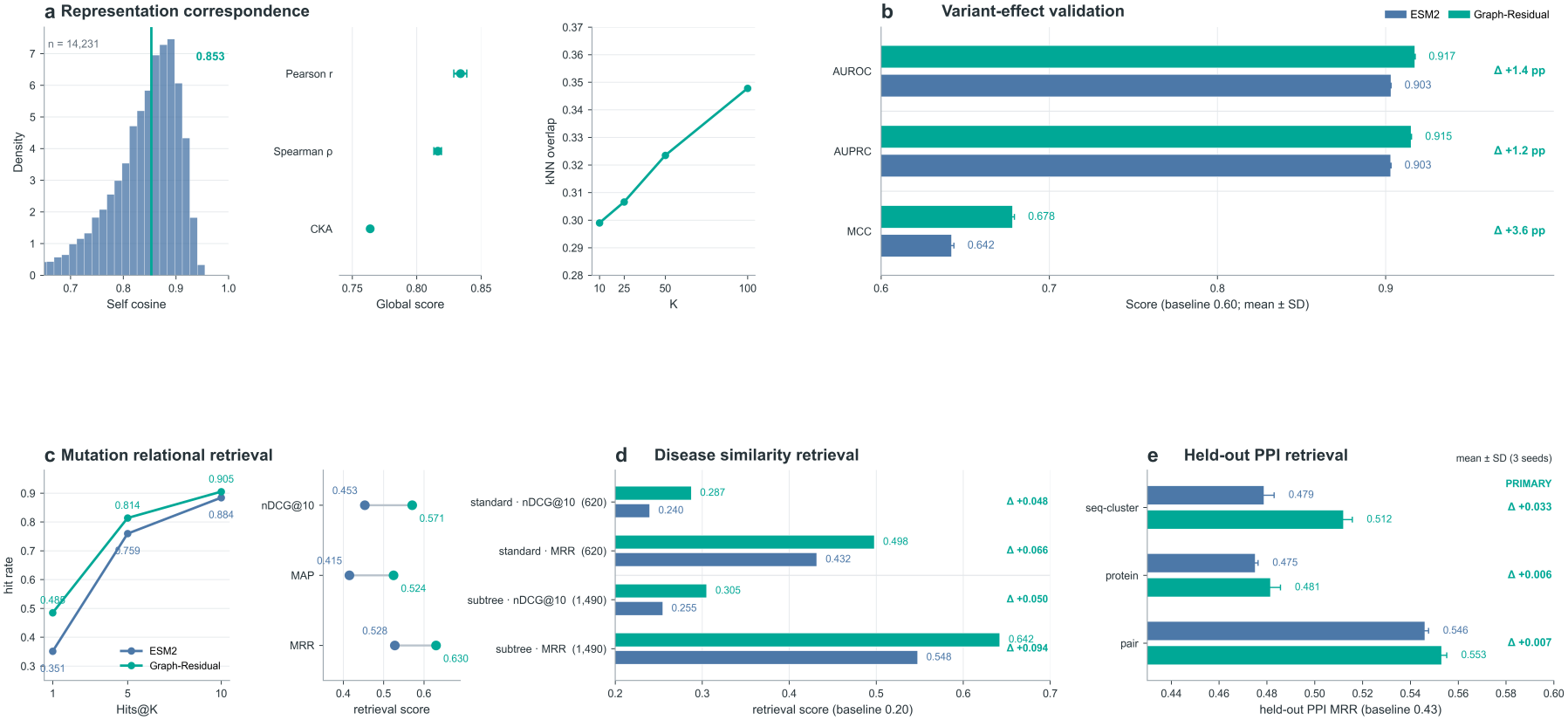
Embedding-level adaptation and selected biological utility of Graph-Residual. **a,** Representation correspondence between the original ESM-2 embedding (*h*_seq_) and the final Graph-Residual embedding (*h*_final_) across the shared 14,231-protein universe. The panel summarizes per-protein self cosine, global pairwise correspondence and local nearest-neighbour retention. **b,** Fixed graph-context ClinVar variant-effect validation on the common protein-group test set across three seeds. Graph-Residual has higher AUROC, AUPRC and MCC than the original ESM-2 representation in this evaluated setting. **c,** Mutation relational retrieval in the audited disease-protein-matched C100 candidate-pool setting. Hits@1, Hits@5, Hits@10, MAP, MRR and nDCG@10 are shown for the original and Graph-Residual representations. **d,** Disease-similarity retrieval under standard and subtree-disjoint evaluation protocols. nDCG@10 and MRR are reported for ESM-2 and Graph-Residual. **e,** Held-out protein–protein interaction retrieval under the pair-disjoint, protein-disjoint and sequence-cluster-disjoint split protocols. The sequence-cluster-disjoint setting is treated as the primary target-isolated evaluation under the fixed observed graph context.

On fixed graph-context ClinVar validation, Graph-Residual improved disease-associated variant-effect classification on the common protein-group test set across three seeds, relative to the original ESM-2 representation (Fig. 2b). Mean AUROC increased from **0.9032** to **0.9173**, mean AUPRC from **0.9030** to **0.9151**, and MCC from **0.6419** to **0.6782**. The increase was observed across discrimination, precision–recall and threshold-dependent criteria within this protocol.

Under the audited disease-conditioned candidate-pool benchmark, Graph-Residual also improved mutation-centred relational retrieval. In the disease-protein-matched C100 setting, Hits@1 increased from **0.351** to **0.485**, Hits@5 from **0.759** to **0.814** and Hits@10 from **0.884** to **0.905**. MRR increased from **0.528** to **0.630**, with corresponding improvements in MAP and nDCG@10 (Fig. 2c).

At the disease level (Fig. 2d), Graph-Residual increased nDCG@10 from **0.2396** to **0.2874** and MRR from **0.4317** to **0.4977**. The same pattern held under the subtree-disjoint protocol, where nDCG@10 increased from **0.2547** to **0.3051** and MRR from **0.5476** to **0.6420**. These gains also persisted under subtree separation, extending the disease retrieval result to a structurally disjoint evaluation setting.

Graph-Residual also improved held-out protein–protein interaction retrieval under pair-, protein- and sequence-cluster-level splits using the fixed observed graph context (Fig. 2e). The improvement remained under the sequence-cluster-disjoint protocol used as the primary target-isolated evaluation: MRR increased from **0.4788** for the original ESM-2 representation to **0.5120** after Graph-Residual adaptation. Consistent with this result, nDCG@10 increased from **0.6047** to **0.6307** (Table 1). The sequence-cluster-disjoint result shows that the improvement persists when closely related proteins are separated between training and evaluation.

**Table 1:** Biological utility and relational organisation of Graph-Residual embeddings.

| **Evaluation** | **Metric** | **ESM-2** | **Graph-Residual** | Δ |
|---|---|---|---|---|
| Variant-effect prediction | AUROC | 0.9032 | **0.9173** | +0.0141 |
|  | AUPRC | 0.9030 | **0.9151** | +0.0121 |
|  | MCC | 0.6419 | **0.6782** | +0.0363 |
| Disease similarity | MRR (standard) | 0.4317 | **0.4977** | +0.0660 |
|  | nDCG@10 (standard) | 0.2396 | **0.2874** | +0.0478 |
|  | MRR (subtree-disjoint) | 0.5476 | **0.6420** | +0.0944 |
|  | nDCG@10 (subtree-disjoint) | 0.2547 | **0.3051** | +0.0504 |
| Held-out PPI | MRR | 0.4788 | **0.5120** | +0.0332 |
|  | nDCG@10 | 0.6047 | **0.6307** | +0.0260 |

Variant-effect results are means across three seeds under the protein-group split. Disease-similarity retrieval is evaluated under standard and subtree-disjoint protocols. Held-out PPI retrieval uses the sequence-cluster-disjoint protocol. Higher values indicate better performance for all metrics.

Together, Fig. 2 and Table 1 show that Graph-Residual extends the ESM-2 representation along two compatible axes: it preserves strong alignment with the sequence base and improves selected tasks that require biological relations. The same adapted space was evaluated for variant-effect prediction, mutation-centred retrieval, disease similarity and protein–protein interaction retrieval, following sequence-based and representation-based approaches used for these tasks [8, 10, 32, 33, 34, 35], with utility depending on the task and evaluation protocol.

The implementation details, complexity accounting and complete numeric records for these comparisons are provided in Supplementary Sections S2, S2.1 and S6, while the representation diagnostics are collected in Supplementary Section S7.

### 2.3 Task alignment determines when added biological context improves relational utility

We next tested when graph context translates into useful prediction. Using AMPLIFY-120M as an independent backbone, we compared four adaptation strategies: a frozen sequence representation (F0), full fine-tuning (F1), LoRA fine-tuning (F2) [36], and Graph-Residual adaptation (F3) (Fig. 3). This comparison distinguishes the availability of external relational information from its utility for a given prediction problem. F0 leaves the backbone frozen, F1 updates the full AMPLIFY backbone and task head, F2 updates LoRA modules and the task head, and F3 trains the Graph-Residual adapter and task head while keeping the backbone frozen. Because their update scopes and trainable parameter counts differ, F1 and F2 are interpreted as adaptation-strategy references, while the shared task protocol provides the comparison basis.

**Figure 3:**
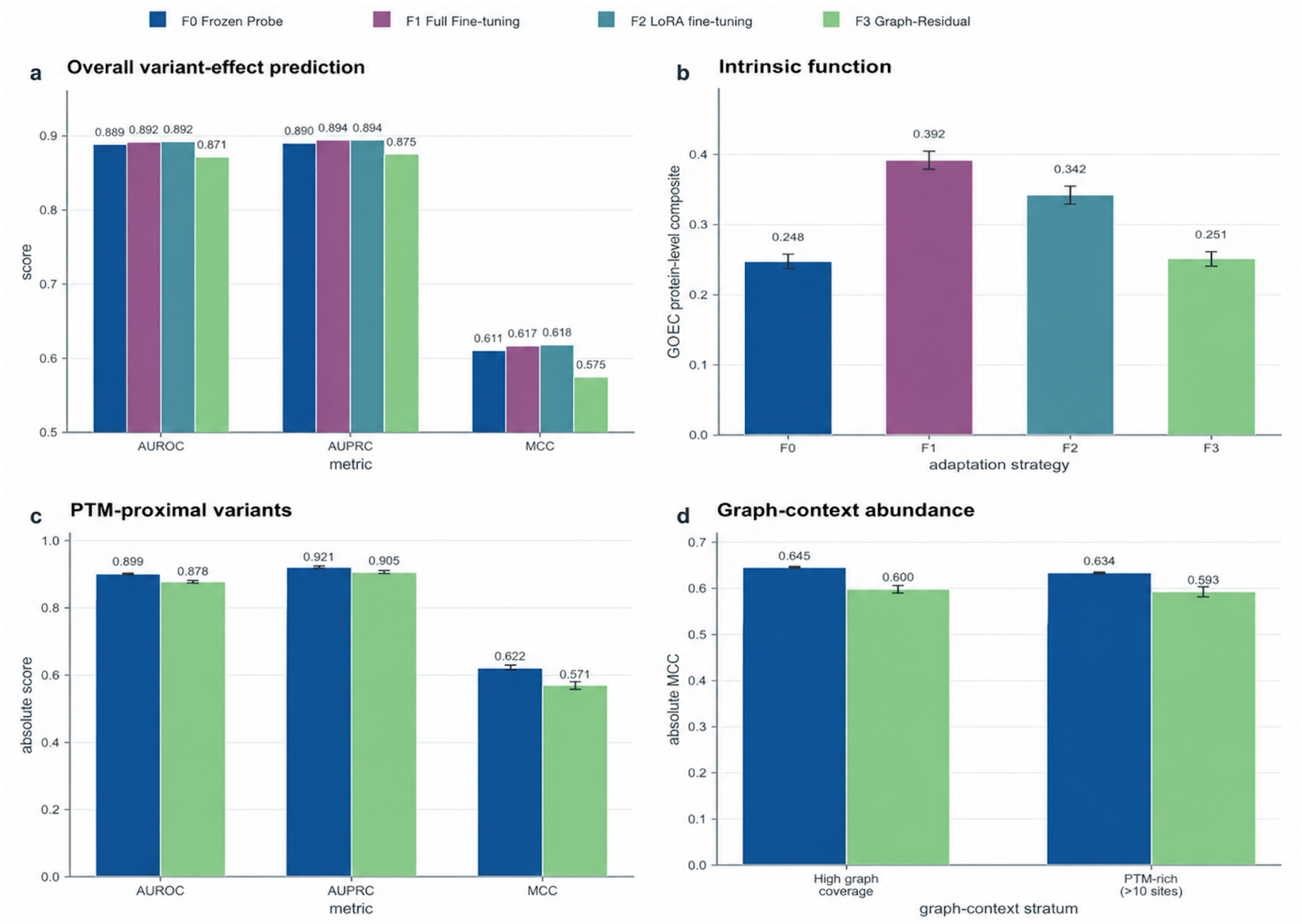
Different adaptation strategies exhibited distinct task-dependent utility profiles. **a,** Overall ClinVar variant-effect prediction on the common protein-group test set containing 51,896 variants, evaluated using AUROC, AUPRC and MCC for four strategies on the AMPLIFY-120M backbone: frozen probe (F0), full fine-tuning (F1), LoRA fine-tuning (F2), and Graph-Residual (F3). **b,** Intrinsic protein-function evaluation using the GO/EC protein-level composite. Points show the mean across three seeds and error bars indicate the corresponding standard deviation. **c,** Effect of Graph-Residual relative to the frozen representation (ΔF3–F0) for 15,975 variants located within 10 amino acids of an annotated post-translational modification site. Effects are shown for AUROC, AUPRC and MCC; the vertical dashed line denotes no difference. **d,** MCC effect of Graph-Residual relative to the frozen representation after stratification by graph-context abundance, including proteins with high graph coverage and proteins with more than ten annotated PTM sites. Error bars in **c,d** show bootstrap uncertainty (*B* = 2,000); multiplicity was controlled using the Holm procedure.

The ClinVar and GO/EC evaluations defined a complementary operating regime for intrinsic sequence and function tasks (Fig. 3a,b). These panels provide task-profile controls, while the relational benchmarks below provide the primary evidence for Graph-Residual utility on relation-defined prediction. This comparison distinguishes the availability of biological context from the downstream task that can use it.

We then tested whether local context abundance could identify the cases that benefit from Graph-Residual. The analysis covered 15,975 variants within ten amino acids of an annotated post-translational modification site and proteins stratified by graph coverage and PTM abundance (Fig. 3c,d). These analyses place the explanatory focus on the relational structure of the downstream task and its match to the encoded graph context.

An additional matched-control audit separated graph correspondence from parameter count and generic fusion. In the locked ClinVar comparison, Graph-Residual achieved AUROC 0.9150 versus 0.9017 for the parameter-matched sequence-only adapter, 0.9092 for concatenation, 0.9064 for additive fusion and 0.8929 for relation-wise shuffled edges. On the locked PPI comparison, Graph-Residual achieved MRR 0.5362 versus 0.5346 for the parameter-matched adapter, 0.5401 for concatenation, 0.5145 for additive fusion and 0.4883 for shuffled edges. The control results identify real graph correspondence and residual fusion as the relevant design axes in the audited comparisons.

To separate relational adaptation from direct graph scoring, we added Direct KG controls on the locked PPI scopes, following standard translational and bilinear knowledge-graph scoring families [37, 38, 39, 40]. On the seven-candidate sequence-cluster-disjoint R1–DirectKG protocol, Graph-Residual reached AUROC 0.604106, compared with 0.488462 for DistMult, 0.456534 for ComplEx and 0.514674 for PLM_CONCAT_KG. On the corresponding 500-candidate R2–DirectKG protocol, the MRR values were 0.028373, 0.016086, 0.018392 and 0.012099. On the H3 R4–DirectKG benchmark, Graph-Residual reached 0.005245, compared with 0.002316 for DistMult and 0.002348 for ComplEx; PLM_CONCAT_KG was not run for R4. These fixed-snapshot comparisons place Graph-Residual in a hybrid regime that combines the sequence prior with graph-derived relational correction. The Direct KG labels distinguish these controls from the AMPLIFY R1-HARD, R2 and H3 R4 comparisons reported below. The complete control and audit records are provided in Supplementary Sections S4 and S6. Representation diagnostics and the task-aligned relational extensions are collected in Supplementary Sections S7–S9, while the reproducibility index is provided in Supplementary Section S10.

These analyses separate **graph-context availability** from **graph-context utility**. Graph coverage, annotation density and proximity to graph-encoded features describe the available context, but the downstream task determines whether that context can be used. We therefore varied the relational scope of the evaluation task to test how the encoded relationships translate into utility.

### 2.4 Relational scope reveals the operating regime of each adaptation strategy

The preceding analyses separated graph-context availability from task utility. We next varied the relational structure required by the downstream problem. Four evaluations covered pairwise discrimination, partner ranking, disease-conditioned retrieval and network-scale completion (Fig. 4). The evaluated benchmarks were restricted to proteins with available graph representations. Graph coverage was complete for ClinVar, PPI, mutation retrieval, disease similarity, R1, R2 and R4, while R3 covered 79.02% of the audited protein universe. Proteins outside the graph-embedding inventory were not included in Graph-Residual inference. The sequence-cluster-separated results therefore provide task-level extrapolation evidence within the fixed observed graph context; the complete coverage audit is reported in Supplementary Section S12.

**Figure 4:**
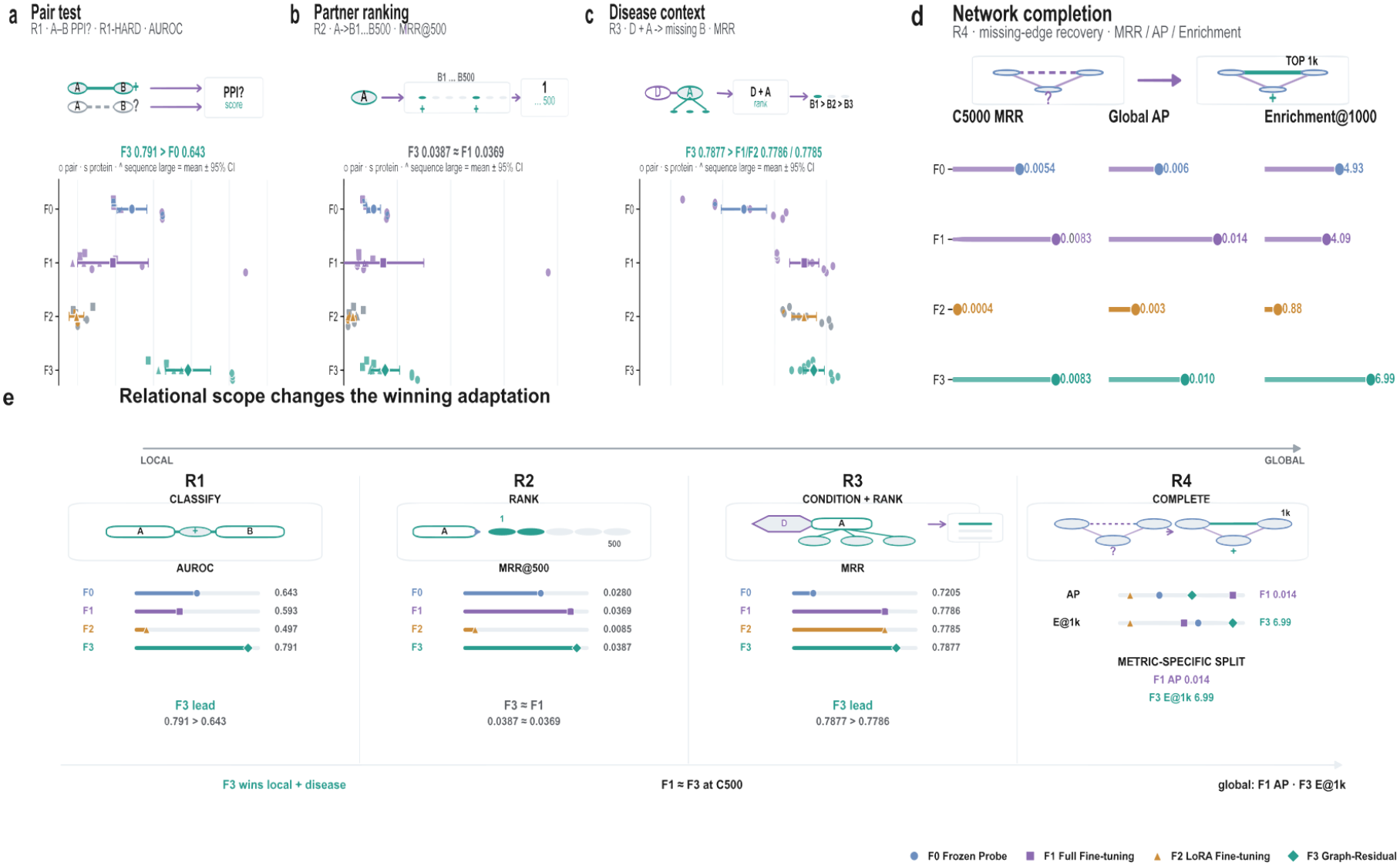
Representative strict-protocol relational-scope results. **a,** R1-HARD pairwise interaction discrimination under the sequence-cluster-disjoint protocol. AUROC is 0.6111, 0.5203, 0.4752 and 0.7467 for F0, F1, F2 and F3, respectively. **b,** R2 partner ranking under the sequence-cluster-disjoint protocol with 500 candidates. MRR@500 is 0.0244, 0.0181, 0.0087 and 0.0284 for F0–F3, respectively. **c,** R3 disease-conditioned ranking under the S3 sequence-cluster-disjoint protocol. MRR is 0.7233, 0.7822, 0.7741 and 0.7735 for F0–F3, respectively. **d,** R4 network completion under the H3 sequence-cluster cold-start protocol. C5000 MRR is 0.00483, 0.00083, 0.00040 and 0.00524 for F0–F3, respectively. Global R4 AP and enrichment are reported separately in Table 2 and Fig. 8. F0, frozen probe; F1, full fine-tuning; F2, LoRA fine-tuning; F3, Graph-Residual. Values are arithmetic means across the three formal seeds; representative protocols were fixed before comparison.

**Table 2:** Relational scope changes the relative utility of protein embedding adaptation strategies.

| **Setting** | **Relational task** | **Metric** | **Highest** | **Score** | **Reference** |
|---|---|---|---|---|---|
| R1 | Pair classifica-tion (R1-HARD; sequence-cluster) | AUROC | **F3** | **0.74674** | F0: 0.61113 |
| R2 | Partner ranking (C500; sequence-cluster) | MRR@500 | **F3** | **0.02837** | F0: 0.02445 |
| R3 | Disease-conditioned ranking (S3; sequence-cluster) | MRR | **F1** | **0.78218** | F3: 0.77353;<br>F0: 0.72331 |
| R4 | Network comple-tion (H3; sequence-cluster cold-start) | C5000 MRR | **F3** | **0.005245** | F0: 0.004826 |
| R4 | Network com-pletion (H1–H3 macro) | Global AP | **F1** | **0.01398** | F3: 0.00982 |
| R4 | Top-ranked recov-ery (H1–H3 macro) | Enrichment@100 | **F3** | **15.9544** | F1: 5.4969 |
| R4 | Top-ranked recov-ery (H1–H3 macro) | Enrichment@1000 | **F3** | **6.9881** | F1: 4.0868 |

F0, frozen probe; F1, full fine-tuning; F2, LoRA fine-tuning; F3, Graph-Residual. R1–R3 and the H3 R4 row report arithmetic means across the three formal seeds under the stated representative strict protocols. The R4 macro rows use the locked H1–H3 protocol macro table. Enrichment@100 is a descriptive operating point; Enrichment@1000 is reported separately and is not interchangeable with Enrichment@100. Higher values indicate better performance. The highest column is task- and metric-specific; each row is read within its stated evaluation setting.

At the most local level, we evaluated whether two proteins form a biological interaction with the R1-HARD pairwise classification task under the sequence-cluster-disjoint protocol (Fig. 4a). Graph-Residual achieved an AUROC of **0.7467**, compared with **0.6111** for the frozen AMPLIFY representation, **0.5203** for full fine-tuning and **0.4752** for LoRA. In this strict representative setting, the relation-aware embedding had the highest point estimate for discriminating the graph-defined protein relationship.

We then increased the competitive scope by asking each query protein to rank its interaction partner among 500 candidates under the sequence-cluster-disjoint R2 protocol (Fig. 4b). Graph-Residual reached an MRR@500 of **0.0284**, compared with **0.0244** for the frozen representation, **0.0181** for full fine-tuning and **0.0087** for LoRA. The relation-aware embedding had the highest point estimate as the task moved from pairwise discrimination to competitive partner ranking. The change in task scope therefore exposes how relational information is recovered, rather than treating graph context as a task-independent signal.

Disease-conditioned retrieval defined a complementary operating regime (R3; Fig. 4c). Under the S3 sequence-cluster-disjoint protocol, the task prioritizes the missing biologically associated protein. Graph-Residual reached an MRR of **0.7735**, improving on the frozen representation at **0.7233** and placing the adapted representation in the same operating range as the parameter-adapted strategies.

We next moved from query-centred retrieval to network-scale missing-edge recovery (R4; Fig. 4d). Under the H3 sequence-cluster cold-start protocol, Graph-Residual achieved the highest point estimate for C5000 MRR at **0.00524**, compared with **0.00483** for the frozen representation, **0.00083** for full fine-tuning and **0.00040** for LoRA. The macro-level R4 analysis separated global reconstruction from top-ranked prioritization. Full fine-tuning provided the highest point estimate for global average precision, whereas Graph-Residual concentrated curated relations most strongly at the top of the ranked list, with the highest point estimates for Enrichment@100 (**15.95**) and Enrichment@1000 (**6.99**).

Across the four evaluations, Graph-Residual had the highest point estimates in the strict PPI settings R1 and R2, improved on the frozen baseline in R3, and had the highest point estimate in the strict H3 R4 C5000 MRR comparison. The macro R4 results further show that the adapted representation concentrates curated relations near the top of the ranked network. These results identify **relation–task alignment** as the operating principle for using the adapted representation: the same relational context can support different forms of utility as the downstream task changes.

The complete R1–R4 matrix, candidate-pool definitions and split records are provided in Supplementary Sections S3, S4 and S6. The disease-conditioned PPI protocol matrix is reported separately in Supplementary Section S9.

The preceding experiments identify task alignment as the condition that turns available relational information into utility. We therefore examined the adapted representation at three levels: global organisation and biological utility, local neighbourhood remodelling, and strategy performance across relational scope, candidate-set size and network-completion objectives.

### 2.5 Task-aligned extensions recover pathway hierarchy and prioritize disease-conditioned partners

We next evaluated whether the adapted representation supports relational organization beyond the core interaction benchmarks. In a frozen-representation Reactome hierarchy task, Graph-Residual increased direct parent–child MRR from 0.4677 to 0.5181. The paired improvement was +0.0505 (95% CI, +0.0435 to +0.0580; Holm-adjusted *p* = 0.01999), with corresponding gains in nDCG@10 and Recall@10. The complete hierarchy matrix and paired bootstrap analysis are provided in Supplementary Section S8.

In a separate disease-conditioned PPI prioritization task, Graph-Residual reached a protocol-macro MRR of 0.7877, compared with 0.7205 for the frozen representation. The paired macro difference was +0.0672 (95% CI, +0.0578 to +0.0765; Holm-adjusted *p <* 0.001), with the protocol-specific results reported in Supplementary Section S9. Together, these analyses connect the same relation-aware representation to pathway hierarchy and disease-conditioned partner prioritization under fixed candidate definitions.

### 2.6 Graph-Residual preserves global sequence structure and selectively remodels local relations

Graph-Residual changed the sequence-derived embedding space while preserving substantial correspondence for individual proteins. Across 14,231 aligned proteins, the median cosine similarity between the original sequence representation and the adapted representation was **0.8534** (95% bootstrap CI, 0.8520–0.8547; Fig. 5a). This indicates that residual adaptation can add relational context while preserving the identity of the sequence-derived representation.

**Figure 5:**
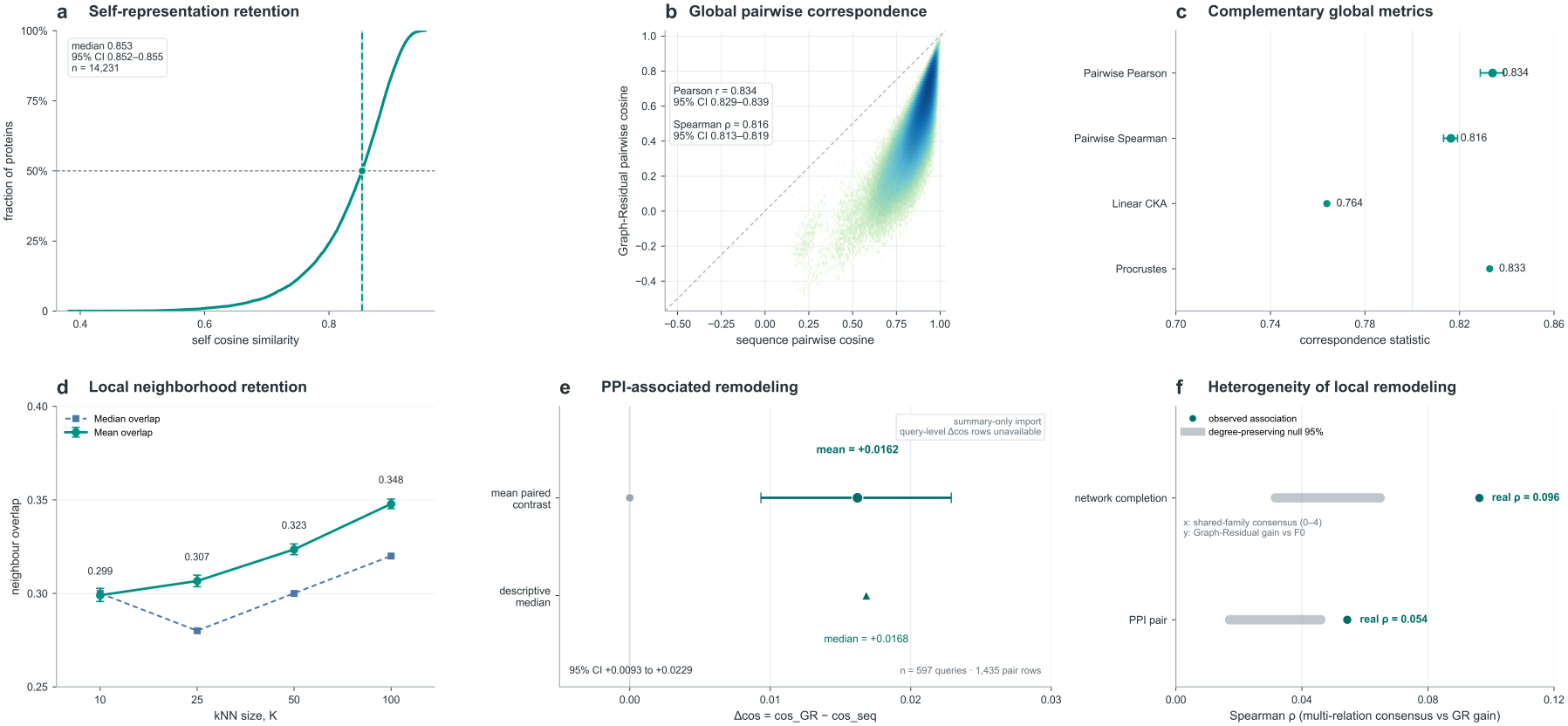
Global representation correspondence and relation-associated remodelling after Graph-Residual adaptation. **a,** Self-representation ECDF/retention across 14,231 aligned proteins. The median self cosine is 0.8534 (95% CI, 0.8520–0.8547). **b,** Global pairwise cosine correspondence for the locked sample of 1,000,000 unique unordered protein pairs (seed = 3,407). **c,** Complementary global metrics: Pearson, Spearman, linear CKA and orthogonal Procrustes similarity. **d,** Mean and median kNN overlap for *K* = 10, 25, 50 and 100; error bars show formal bootstrap confidence intervals for the mean. **e,** Query-level remodelling contrast between curated PPI pairs and matched unobserved controls, with the paired effect and its confidence interval. **f,** Descriptive association between the pre-prediction multi-relation consensus score and Graph-Residual gain over the frozen F0 baseline, shown relative to the degree-preserving random-stub-overlap null distribution.

Global pairwise structure also remained similar between the sequence and Graph-Residual spaces. Pairwise cosine similarities showed Pearson *r* = **0.834** (95% CI, 0.829–0.839) and Spearman *ρ* = **0.816** (95% CI, 0.813–0.819), while linear CKA was **0.764** and Procrustes similarity was **0.833** (Fig. 5b,c). These complementary measures support global correspondence alongside local reorganisation.

Global correspondence coexisted with measurable local neighbourhood reorganisation. Mean k-nearest-neighbour overlap increased from **0.299** at *K* = 10 to **0.348** at *K* = 100, with intermediate means of **0.307** and **0.323** at *K* = 25 and *K* = 50, respectively. The adapted space retains a measurable fraction of local neighbours while allowing relation-associated updates (Fig. 5d).

For the tested held-out PPI relation, similarity changes were larger for curated PPI pairs than for matched unobserved control pairs. At the query level, the mean paired difference in similarity shift was **+0.0162** (95% bootstrap CI, +0.0093 to +0.0229; 597 queries; Fig. 5e). This supports relation-associated remodelling in the tested PPI comparison.

Panel **f** used a pre-prediction multi-relation consensus score, defined as the unweighted sum from 0 to 4 of binary support indicators for shared Disease, Pathway, PTM and Mutation families, together with Graph-Residual gain over the frozen F0 baseline. For retrieval, gain was defined as 1*/r*_GR_ *−* 1*/r*_F0_; for network completion, it was defined as RR_GR_ *−* RR_F0_. Spearman *ρ* was **0.054** for the PPI-pair task, relative to a degree-preserving random-stub-overlap null interval of 0.017–0.046, and **0.096** for network completion, relative to a null interval of 0.032–0.065 (Fig. 5f). Both values were above the corresponding degree-preserving null intervals, linking pre-prediction relational support with Graph-Residual gain in the tested tasks.

Together, the analyses show that Graph-Residual retains substantial global sequence-derived structure while selectively remodelling local neighbourhoods in association with the tested PPI relation.

### 2.7 Local remodelling identifies query-specific relational gains

We next examined local Graph-Residual effects through neighbourhood composition, held-out partner rank and query-level variation. The quantitative conclusions below come from the formal high-dimensional neighbourhood and ranking analyses, not from a low-dimensional projection (Fig. 6).

**Figure 6:**
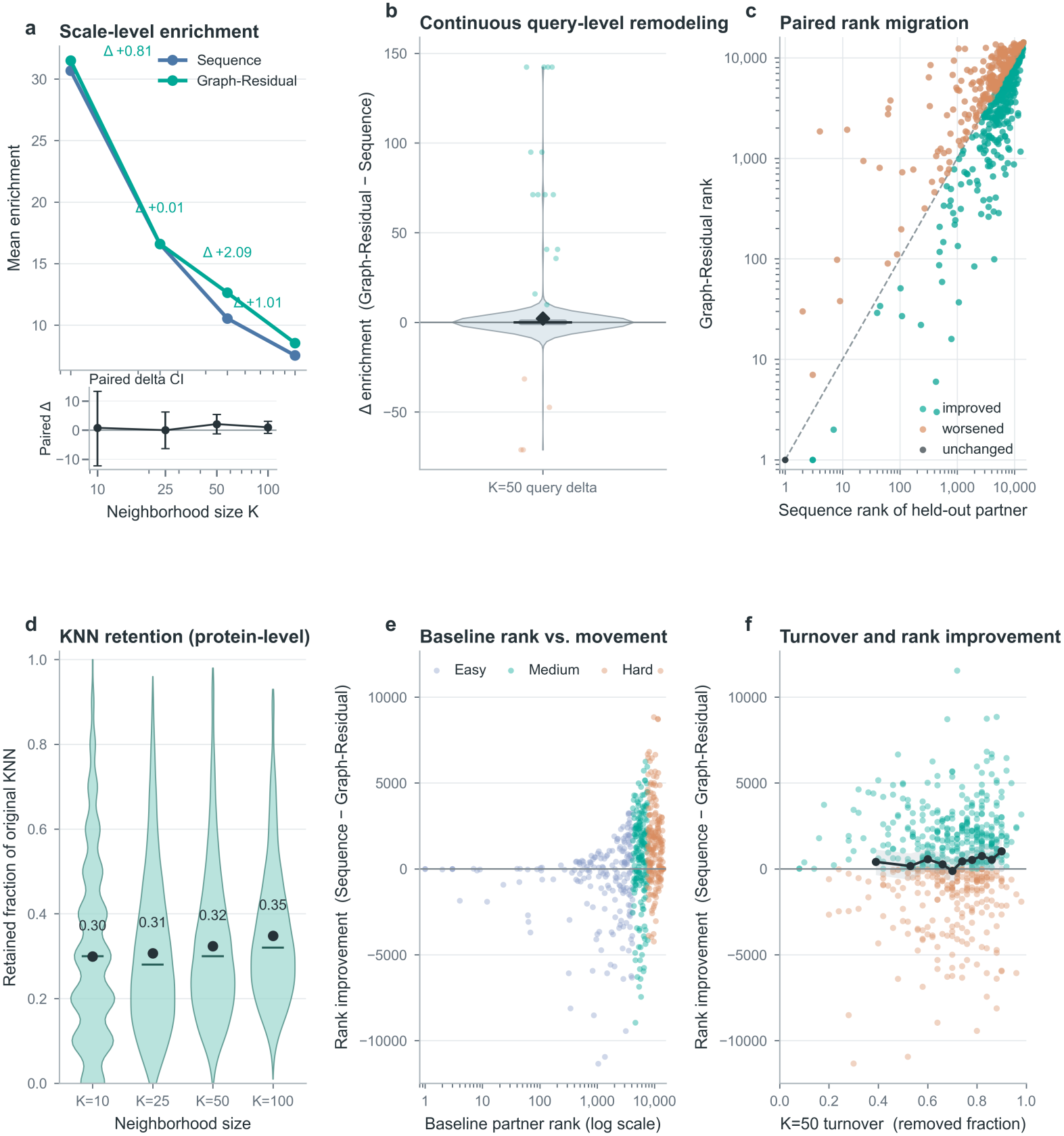
Query-specific local consequences of neighbourhood remodelling. **a,** Mean enrichment of held-out positive partners across neighbourhood sizes *K* = 10, 25, 50 and 100, with the paired Graph-Residual minus Sequence delta and its bootstrap confidence interval. **b,** Continuous query-level *K* = 50 enrichment changes for all 597 formal queries; the full observed distribution is retained, and hit-count outcome categories are shown only as annotations. **c,** Paired held-out-partner ranks in the common candidate universe, with exact rank-improved, rank-worsened and rank-unchanged categories. Exact same-rank classification is distinct from the locked *K* = 50 hit-count outcome. **d,** Protein-level kNN retention distributions for *K* = 10, 25, 50 and 100 across 14,231 proteins. **e,** Baseline sequence rank versus partner-rank improvement, *r*_seq_ − *r*_GR_, across difficulty strata defined from the baseline before Graph-Residual outcomes were examined. **f,** *K* = 50 neighbourhood turnover versus partner-rank improvement, with Spearman *ρ* = 0.075 (95% CI, *−*0.006 to +0.155).

Across neighbourhood sizes *K* = 10, 25, 50 and 100, mean enrichment shifts were positive across the tested scales. We report these scale-specific values as descriptive operating points. At the locked *K* = 50 point, mean enrichment increased from **10.54** to **12.63**, a paired difference of **+2.09**; the 95% bootstrap interval (*−*1.22 to +5.44) (Fig. 6a). The corresponding mean shifts were +0.81, +0.01 and +1.01 at *K* = 10, 25 and 100, respectively. The scale analysis therefore provides a direct view of where local relational concentration emerges.

At the query level, the distribution captures relational gains concentrated in specific cases (Fig. 6b). The largest partner-rank movements occurred among queries whose baseline partners were relatively poorly ranked (Fig. 6c), identifying the cases in which relational context most changes retrieval.

Protein-level neighbourhood retention varied across the representation space. Mean overlap was approximately 0.30–0.35 over *K* = 10–100, with individual proteins differing in how much of their neighbourhood they retained (Fig. 6d).

Local effects also varied with baseline retrieval difficulty. In strata defined solely from the sequence baseline before examining Graph-Residual outcomes, the largest observed mean shift was in the medium-difficulty group (+0.040), compared with +0.005 in the easy group and +0.015 in the hard group (Fig. 6e). The largest observed shift was therefore concentrated in the medium-difficulty stratum.

Neighbourhood turnover showed a small positive point estimate for held-out partner-rank improvement (Spearman *ρ* = **0.075**, 95% CI *−*0.006 to +0.155; Fig. 6f). We report this association descriptively, alongside the stronger task-level retrieval results.

Together, the global and local analyses show that Graph-Residual preserves the main sequence geometry while creating query-specific relational gains. The main findings are summarized in Table 3.

**Table 3:**
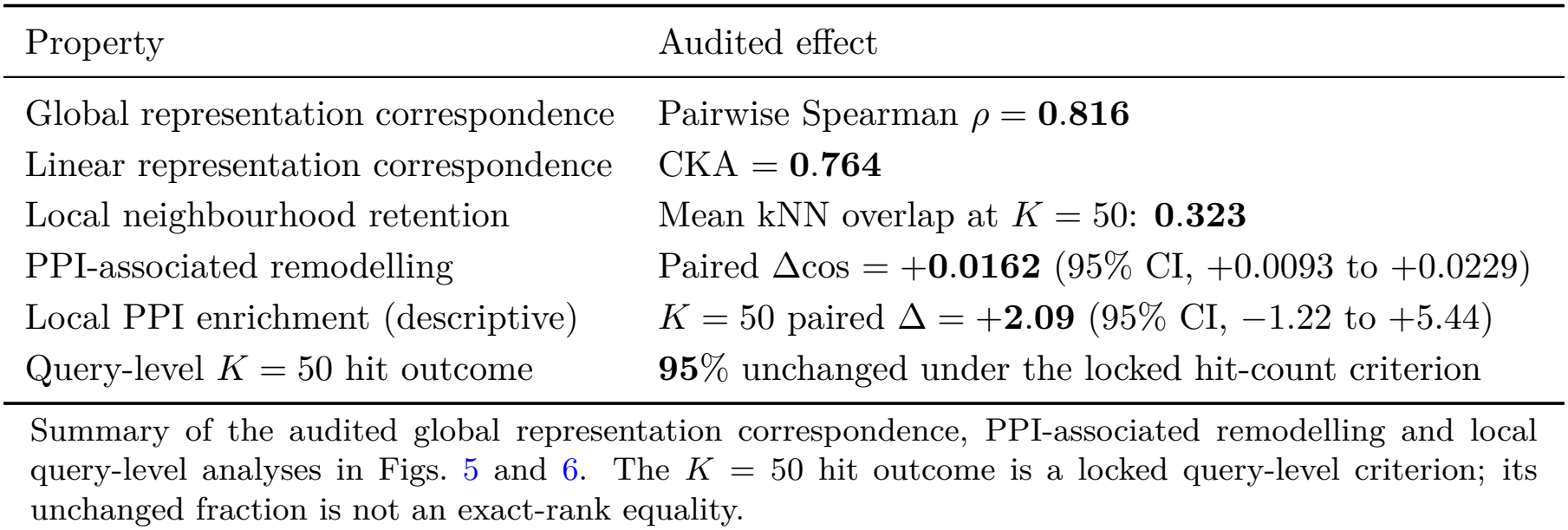
Key effects of Graph-Residual adaptation.

| Property | Audited effect |
|---|---|
| Global representation correspondence | Pairwise Spearman *ρ* = **0.816** |
| Linear representation correspondence | CKA = **0.764** |
| Local neighbourhood retention | Mean kNN overlap at *K* = 50: **0.323** |
| PPI-associated remodelling | Paired Δcos = +**0.0162** (95% CI, +0.0093 to +0.0229) |
| Local PPI enrichment (descriptive) | *K* = 50 paired Δ = +**2.09** (95% CI, −1.22 to +5.44) |
| Query-level *K* = 50 hit outcome | **95**% unchanged under the locked hit-count criterion |

Summary of the audited global representation correspondence, PPI-associated remodelling and local query-level analyses in Figs. 5 and 6. The *K* = 50 hit outcome is a locked query-level criterion; its unchanged fraction is not an exact-rank equality.

### 2.8 Relational adaptation transfers across diverse downstream biological tasks

The preceding analyses showed that Graph-Residual preserves the sequence representation while reorganising relation-sensitive neighbourhoods. We next asked whether the same controlled residual could provide utility across biological tasks with distinct labels, candidate spaces and evaluation objectives. Figure 7 brings these settings together using locked task definitions and the strongest available non-Graph-Residual comparator for each task.

**Figure 7:**
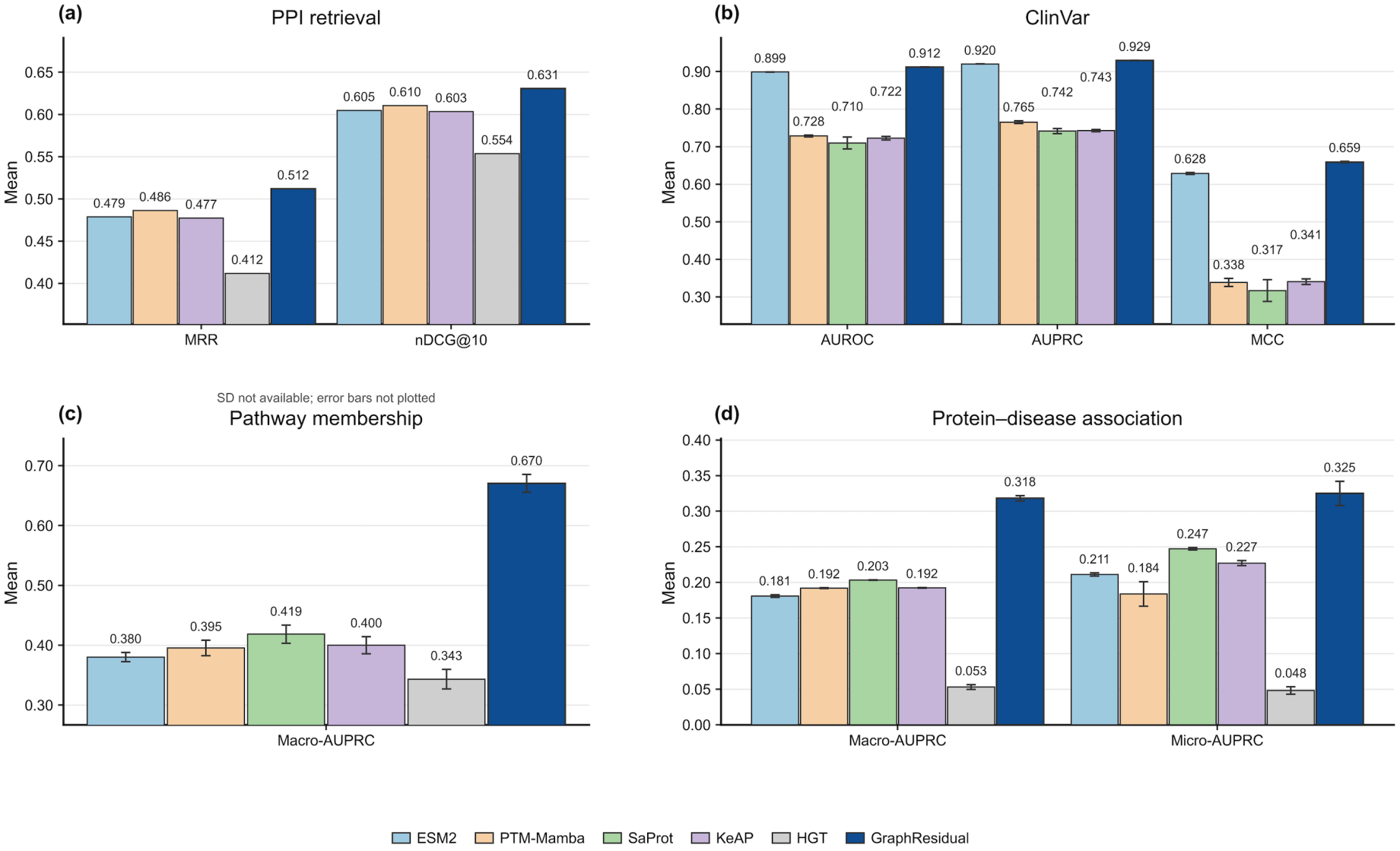
Cross-task downstream utility of Graph-Residual. (a) Seven-candidate protein–protein interaction retrieval with one observed positive and six unlabeled candidates across 1,435 queries, evaluated by MRR and nDCG@10. (b) Retrospective matched ClinVar extension on 63,942 variants using AUROC, AUPRC and MCC. (c) Reactome pathway-membership prediction over 22 labels under target-edge-masked representation training, evaluated by macro-AUPRC. (d) Open Targets protein–disease association prediction on 5,258 common-valid proteins and 12 labels, evaluated by macro-AUPRC and micro-AUPRC. Bars show means; error bars denote seed-level or bootstrap variation. Complete protocols and numerical summaries are provided in Supplementary Sections S3–S6 and S9–S10.

In the seven-candidate PPI retrieval setting, Graph-Residual achieved the highest mean MRR (0.5120) and nDCG@10 (0.6307), compared with 0.4862 and 0.6104 for PTM-Mamba, the strongest non-Graph-Residual comparator. The paired gains were +0.0258 MRR (95% bootstrap CI, [+0.0084,+0.0442]) and +0.0202 nDCG@10 (95% bootstrap CI, [+0.0071,+0.0341]). Together, these results place the residual interface directly in the partner-retrieval setting for which relational neighbourhoods provide a natural ranking signal.

The ClinVar extension evaluated five models on a common-valid matched set of 63,942 variants, comprising 20,970 training variants, 5,772 validation variants and 37,200 test variants. Graph-Residual reached AUROC 0.9116, AUPRC 0.9293 and MCC 0.6587, with the corresponding ESM-2 values of 0.8988, 0.9200 and 0.6284. The Graph-Residual–ESM-2 improvements were +0.0128 AUROC (95% bootstrap CI, [+0.0098,+0.0159]), +0.0093 AUPRC ([+0.0067,+0.0121]) and +0.0303 MCC ([+0.0218,+0.0392]). The matched extension used protein-identity-clustered bootstrap resampling with 5,000 valid resamples, linking the broader downstream layer to the same protein-group evaluation logic used in the core analysis.

For Reactome pathway membership, Graph-Residual achieved a macro-AUPRC of 0.6705 across 22 labels, compared with 0.4185 for SaProt, the strongest non-Graph-Residual comparator. The paired macro-AUPRC improvement was +0.2520 (95% bootstrap CI, [+0.1792,+0.3214]), accompanied by a micro-AUPRC improvement of +0.3055 (95% bootstrap CI, [+0.2295,+0.3749]). The representation training protocol masked target edges before validation and test representations were constructed, so the result measures transfer of relational context into pathway-membership prediction under a task-aligned information-access design.

On Open Targets Platform 26.06 protein–disease associations, Graph-Residual achieved macro-AUPRC 0.3181 and micro-AUPRC 0.3250 across 12 labels and a test set of 790 proteins, compared with 0.2033 and 0.2472 for SaProt. The corresponding paired improvements were +0.1148 macro-AUPRC (95% bootstrap CI, [+0.0746,+0.1757]) and +0.0778 micro-AUPRC (95% bootstrap CI, [+0.0227,+0.1357]). Here, a zero label denotes the absence of a qualifying curated direct association under the locked source contract, providing a consistent target definition for the multilabel evaluation.

Across these four downstream layers, the residual interface produced its clearest gains when the evaluation required retrieval, ranking or relation-aware classification. The shared pattern across interaction, variant-effect, pathway and disease-association tasks supports a task-aligned view of relational adaptation: the sequence embedding remains the foundation, while the residual supplies context matched to the biological relation being predicted.

### 2.9 Task and scale determine where relation-aware adaptation delivers value

The preceding analyses focused on the structure of the Graph-Residual representation. We returned to the comparative adaptation setting to map its utility across relational scope, candidate competition and the network-completion objective (Fig. 8).

**Figure 8:**
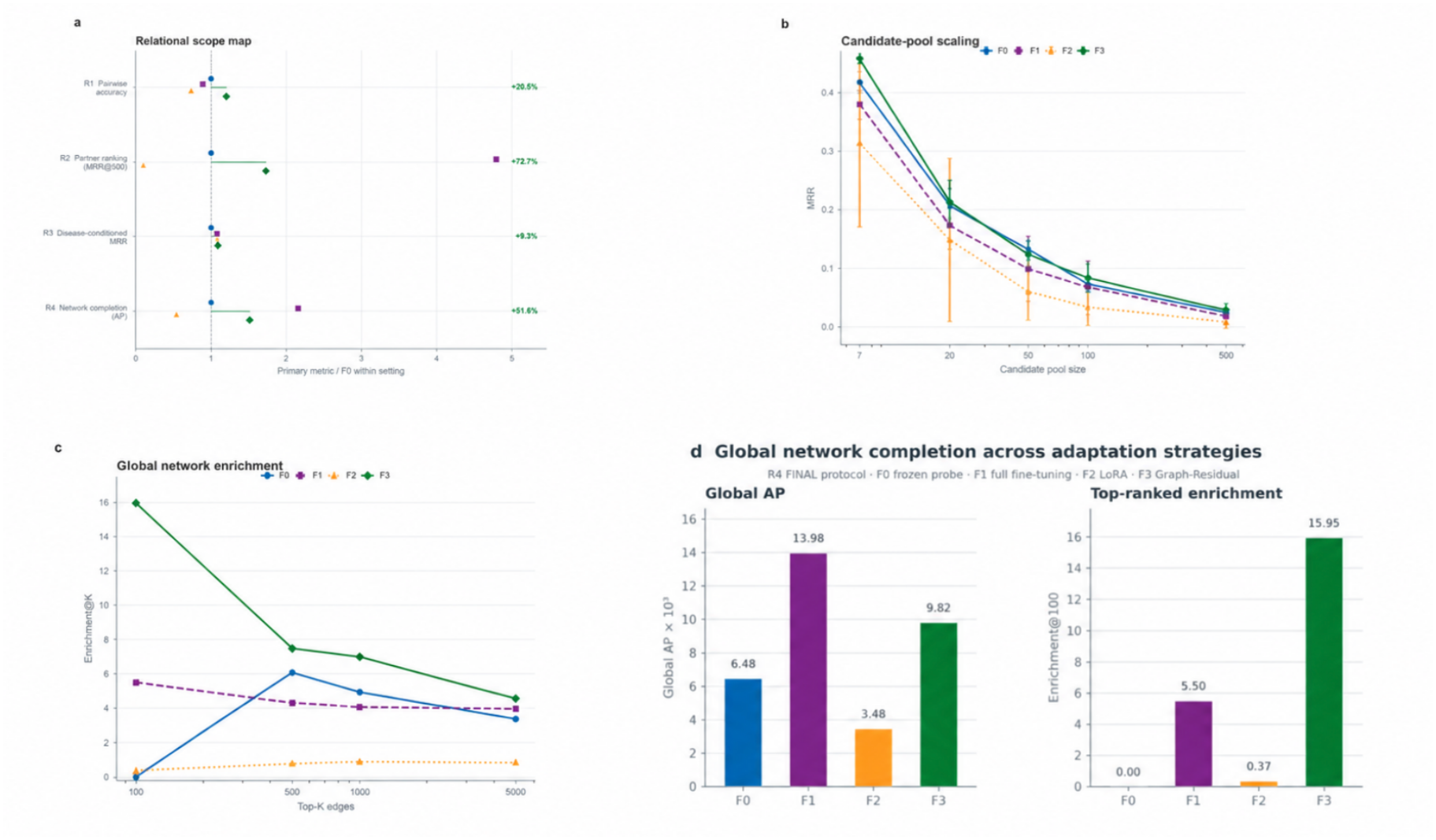
Task- and scale-dependent utility across adaptation strategies. **a,** Relational-scope map using representative strict protocols: R1-HARD sequence-cluster-disjoint AUROC, R2 sequence-cluster-disjoint MRR@500 at C500, R3 S3 sequence-cluster-disjoint MRR and R4 H3 sequence-cluster cold-start C5000 MRR. Each primary metric is normalized to the corresponding F0 value; percentages annotate the relative F3 gain. **b,** Candidate-pool scaling for the sequence-cluster-disjoint R2 partner-ranking protocol. MRR is shown for F0–F3 as the candidate pool increases from 7 to 500. **c,** Descriptive H1–H3 macro R4 enrichment curves across the reported top-*K* cutoffs, including separate Enrichment@100 and Enrichment@1000 values. **d,** H1–H3 macro R4 comparison. The left panel reports global average precision (shown as AP ×10^3^), and the right panel reports Enrichment@100. F0, frozen probe; F1, full fine-tuning; F2, LoRA fine-tuning; F3, Graph-Residual.

The four formal relational settings were summarized using each task’s primary metric normalized to the corresponding frozen AMPLIFY representation (F0) (Fig. 8a). This within-setting normalization places tasks with different native metrics on a common relative scale while keeping their raw values task-specific. Panel a uses the representative strict protocols: R1-HARD sequence-cluster-disjoint AUROC, R2 sequence-cluster-disjoint MRR@500 at C500, R3 S3 sequence-cluster-disjoint MRR and R4 H3 sequence-cluster cold-start C5000 MRR. In these four representative strict settings, Graph-Residual (F3) showed positive relative gains over F0, with gains of **+22.2%** in R1, **+16.0%** in R2, **+6.9%** in R3 and **+8.7%** in R4. The percentages summarize relative gains within each setting; the raw metrics remain task-specific.

Candidate-pool scaling tested competitive retrieval over a range of pool sizes (Fig. 8b). As the candidate pool increased from 7 to 500 proteins, MRR decreased for all four strategies, consistent with the greater difficulty of partner ranking. F3 remained competitive across the range, with its separation from full fine-tuning varying across candidate-set sizes. The result maps the operating range in which relational adaptation contributes most to competitive retrieval.

A similar dependence on scale appeared in network completion (Fig. 8c). The macro R4 analysis reports Enrichment@100 and Enrichment@1000 as separate descriptive operating points. Graph-Residual had the highest point estimates at both cutoffs, reaching **15.95** at *K* = 100 and **6.99** at *K* = 1000. These endpoints report distinct operating points, with *K* = 100 providing the greater concentration of curated relations in the ranked list.

The distinction between global reconstruction and top-ranked prioritization was clearest in the final R4 comparison (Fig. 8d). Graph-Residual had the highest point estimate for top-ranked enrichment (**Enrichment@100 = 15.95**), compared with **5.50** for F1; at *K* = 1000, the corresponding values were **6.99** and **4.09**. The two metrics therefore expose complementary forms of network utility, with Graph-Residual concentrating curated relations near the top of the ranked network.

Together, Fig. 8 extends the relation–task alignment shown in Fig. 4. Relational scope, candidate-set size and evaluation objective determine how the structure encoded by the adapted embedding is expressed in retrieval and network completion.

## 3 Discussion

Graph-Residual offers an embedding-level route for adding heterogeneous biological context to pretrained protein representations. Its central design assigns complementary roles to the two information sources: the sequence embedding supplies the molecular prior, while the graph residual introduces relationships among proteins, variants, pathways and disease phenotypes.

The correspondence–remodelling analysis shows how this division appears in the representation space. Across 14,231 proteins, the median self cosine was 0.8534, while pairwise correspondence remained high (Pearson *r* = 0.834, Spearman *ρ* = 0.816, linear CKA = 0.764 and Procrustes similarity = 0.833). At the same time, local neighbourhoods were reorganised in association with the tested PPI relation. This combination gives Graph-Residual a concrete representation-level identity: sequence structure remains visible while relation-associated geometry is added where downstream ranking can use it.

The local analyses provide query-level resolution for this change. At the locked *K* = 50 operating point, mean PPI enrichment increased from 10.54 to 12.63, with a paired difference of +2.09. The largest rank movements were concentrated among queries whose baseline partners were relatively poorly ranked, and the medium-difficulty stratum showed the largest observed mean shift (+0.040). These results identify the cases in which relational context most changes partner retrieval.

The task map shows that downstream utility depends on how the task uses relational information. Graph-Residual led strict pairwise interaction discrimination (R1 AUROC 0.7467), competitive partner ranking (R2 MRR@500 0.0284) and strict H3 network completion (C5000 MRR 0.00524). It also produced the highest point estimates for top-ranked network recovery, with Enrichment@100 of 15.95 and Enrichment@1000 of 6.99. These settings all ask the representation to recover or prioritise graph-defined relationships, making them the clearest expression of the method’s intended advantage.

The same residual interface transferred across the two evaluated backbones, ESM-2 and AMPLIFY-120M. The matched controls further show that real graph correspondence and residual fusion are the informative design axes in the audited comparisons, while Direct KG controls place the method in a hybrid regime that combines sequence and relational information.

The task-aligned extensions provide a further test of this pattern. Graph-Residual improved direct parent–child Reactome retrieval and disease-conditioned PPI prioritization under fixed candidate definitions, extending the evidence from interaction recovery to pathway organization and disease-specific partner ranking. These results are detailed in Supplementary Sections S8 and S9.

Figure 7 summarises these results across four task interfaces with distinct biological labels and candidate structures. The same residual formulation improved seven-candidate interaction retrieval, the matched ClinVar extension, Reactome pathway membership and Open Targets protein–disease association prediction. The pattern identifies a practical role for Graph-Residual as a relational context layer: sequence features provide the stable representation, and the residual supplies task-aligned information for prioritization and relation-aware classification.

Graph-Residual provides a controlled interface for connecting sequence-trained protein language models with heterogeneous biological knowledge. It preserves the sequence prior, selectively reorganises local relations and delivers its clearest value when the evaluation task asks for relation-aware discrimination, ranking or top-ranked network recovery.

## 4 Conclusion

Graph-Residual adds heterogeneous biological context to pretrained protein representations through a controlled embedding-level residual. The adapted space preserves global sequence structure, selectively reorganises local relations and improves matched variant, disease and interaction tasks. Across ESM-2 and AMPLIFY-120M, its clearest gains appear in strict relational discrimination, competitive partner ranking and top-ranked network recovery. The pathway-hierarchy and disease-conditioned prioritization analyses extend the results to structured biological organization and partner ranking. Together, the results indicate that relation–task alignment guides the use of graph-derived context with protein language models.

### 4.1 Limitations and future directions

The current inference interface uses proteins with precomputed node-level graph representations summarized in the coverage audit. Within this inventory, sequence-cluster-separated benchmarks evaluate task-level extrapolation using the observed graph context. The neighbourhood-generated extension further constructs relational context from sequence features and observed interaction neighbourhoods for partner prioritization.

## 5 Methods

### 5.1 Construction of the heterogeneous biological graph

The heterogeneous graph contains disease, mutation, protein, post-translational modification (PTM) and pathway entities. It contains 19,019 disease nodes, 1,055,821 mutation nodes, 14,231 protein nodes, 166,288 PTM nodes and 2,791 pathway nodes. Relations connect entities across molecular and phenotypic levels, including mutation–protein, protein–PTM, protein–pathway and disease-associated relations. We harmonized identifiers, removed duplicates and filtered relations before constructing the graph. We computed all downstream graph statistics, including the protein degree used in the stratification analyses, from the finalized heterogeneous graph rather than the held-out PPI evaluation graph. The graph draws on ClinVar, UniProt, Reactome, Disease Ontology and curated PTM resources [41, 42, 43, 44, 45, 46, 47, 48, 49, 50, 51, 52, 53, 54]. The graph is treated as a fixed observed context snapshot for the reported analyses. We do not apply knowledge-graph completion or inject predicted edges into this snapshot before downstream evaluation.

### 5.2 Protein language model embeddings

We obtained protein sequence representations from the pretrained ESM-2 and AMPLIFY backbones used in the corresponding experiments [1, 25, 3, 7]. Protein-level embeddings came from residue-level hidden states using the pooling procedure implemented in the analysis pipeline. We aligned original and adapted embeddings by protein identifier before analysing the representation space. All comparisons between an original and a Graph-Residual embedding therefore use the same protein cohort.

### 5.3 Graph representation learning

Graph-derived node representations used a fixed 64-dimensional input state, following a typed heterogeneous graph representation-learning setup [14, 15, 16, 17, 55, 56, 57]. For each node type, a two-layer MLP projected 64 dimensions to 256 and then 640 dimensions with ReLU activations, no dropout and LayerNorm. We scored six forward and reverse message-passing directions, giving 12 scored relation directions. For a source state *h_i_*, relation parameter *R_r_* and destination state *t_j_*, the diagonal bilinear score was

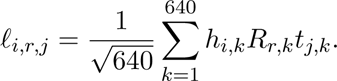

Disease and pathway nodes used the graph branch alone; for an invalid sequence input, the implementation likewise fell back to the graph representation. We kept graph representation learning separate from task scoring. For the PPI splits, reserved target edges were removed from the representation-learning and evaluation constructions, while the remaining fixed graph context was available across each split. The resulting evaluation tests task-level extrapolation under a fixed observed graph context.

### 5.4 Graph-Residual adaptation

Graph-Residual uses the pretrained protein language model embedding as its base and adds graph-derived information as a residual correction, consistent with parameter-efficient adapter formulations that preserve a pretrained backbone while introducing task-specific updates [58, 36]. The two evaluated implementations used the following fixed interfaces.

For ESM-2, we defined the graph residual as *r_t_* = MLP*_t_*(*g_t_*) and the adapted state as

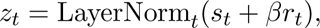

where *β* was zero-initialized and clamped to [*−*0.05, 0.05]. The ESM-2 adaptation objective was relation BCE plus 0.2 preservation loss and 0.01 residual regularization. For each positive relation, we sampled one destination-corrupted negative uniformly within the destination node type; known positives were not explicitly excluded from this pool. We optimized with AdamW (learning rate 10*^−^*^3^, weight decay 10*^−^*^5^), batch size 1,024, 120 steps per epoch, 20 epochs, seed 42 and gradient clipping at 1, without a scheduler. The lowest training composite selected the reported state from frozen cached ESM-2 embeddings. The adapter contained 1,463,041 parameters.

For AMPLIFY, we fixed the graph input at 64 dimensions and used four 64-to-640 projections with a 640-dimensional alignment. With *u_s_* = normalize(*s*) and *u_g_* = normalize(*A*(*P* (*g*))), the gate and residual were

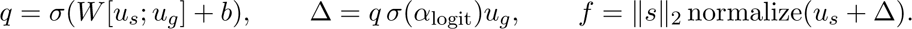

We used no cross-attention. The objective was relation BCE plus 0.05 alignment cross-entropy and 0.1 preservation loss, with selected relation weight 0.1 and real-versus-shuffled destination permutations. We trained the adapter with frozen backbone representations using AdamW (learning rate 3 *×* 10*^−^*^4^, weight decay 0.01), protein batch size 128, edge batch size 256, 817 steps per epoch, 20 epochs, 5% warm-up, cosine decay, gradient clipping at 1 and seeds 42, 3,407 and 2,026. The best validation dimensionless score determined checkpoint reload; we did not use the test set for selection. The AMPLIFY adapter contained 579,202 parameters (347,287 for the GO/EC F3 model).

### 5.5 Graph representation availability and inference scope

Graph-Residual uses precomputed node-level graph embeddings as inputs to the residual adaptation module. For a protein with an available graph embedding, the graph representation is projected into the PLM feature space and incorporated through the residual pathway.

The current inference interface is defined over the precomputed graph-embedding inventory. The reported sequence-cluster-separated benchmarks evaluate extrapolation through task splits and observed relational context within this inventory. The neighbourhood-generated extension adds a complementary route for partner prioritization by constructing relational context from sequence features and observed interaction neighbourhoods.

### 5.6 Graph coverage audit

The audited universe contained 18,009 proteins, of which 14,231 had sequence embeddings and 14,231 had graph embeddings, giving 79.02% graph coverage and 3,778 proteins without graph context. Task coverage was complete for ClinVar, PPI, mutation retrieval, disease similarity, R1, R2 and R4. R3 covered 79.02% of the audited protein universe. These counts describe the inference coverage of the reported implementation and do not alter any benchmark split, model parameter or evaluation metric.

### 5.7 Disease-associated variant evaluation

We evaluated variant-effect prediction on the common ClinVar protein-group test set used throughout the study. The final test cohort contains 51,896 variants, evaluated across three random seeds. We computed AUROC, area under the precision–recall curve (AUPRC) and Matthews correlation coefficient (MCC) from the corresponding held-out predictions. We evaluated the original and Graph-Residual representations under identical protein-group splits. The ClinVar classifier consumes a 640-dimensional mutation/site vector, followed by LayerNorm, an optional MLP and a binary prediction head. It does not receive an explicit disease vector or a WT–MUT difference vector. This evaluation is positioned alongside sequence-language and structure-aware variant-effect predictors that use evolutionary or structural information [8, 31, 9, 10]. The protein-group label defines the split strategy and is not an input feature [41]. The archived provenance package retains the formal ClinVar split ledgers, test identifiers, strict disease–mutation graph snapshots and the finalized leakage-audit outputs.

### 5.8 Mutation relational retrieval

We used the formal Task43 disease–mutation benchmark for mutation relational retrieval. Positives were restricted to Tier A+B evidence, covering 427 eligible diseases and 6,095 positive disease–mutation pairs. The audited candidate universe contains 21,846 candidate mutations. The Figure 2c comparison used the disease-protein-matched C100 protocol. Candidate pools were locked before scoring, and the test set was not used for model selection. The S1–S4 disjoint protocols in the benchmark are edge-, mutation-, protein- and sequence-cluster-disjoint, respectively. For each disease query, the original and Graph-Residual representations were scored against the same pre-locked candidate pool and ranked without changing the candidate definition. For the task-specific disease–mutation ranker, the audited input was [*disease, wt, mut, delta, disease × delta, |disease − mut|, host*]. The 127-residue WT and MUT windows were mapped to 640-dimensional vectors and the host graph representation was 195-dimensional. The ranker was `LayerNorm(7*640)->4480->512->128->1` with listwise loss. Hits@1, Hits@5, Hits@10, MAP, MRR and nDCG@10 were computed from the resulting ranked candidates. Candidate mutations outside the formal positive set are unobserved candidates rather than guaranteed biological negatives.

### 5.9 Disease similarity retrieval

We evaluated disease-similarity retrieval under standard and subtree-disjoint protocols. For each disease query, candidate diseases were ranked with the representation-space retrieval score used in the analysis pipeline. We computed mean reciprocal rank and normalized discounted cumulative gain at rank 10 (nDCG@10) from the ranked outputs. The subtree-disjoint protocol uses the ontology-based separation in the final evaluation artifacts and is reported separately from the standard protocol.

### 5.10 Benchmark construction and leakage controls

The formal ClinVar split contained 53,386 rows. We filtered 1,355 reference-mismatch rows and 135 out-of-range rows, leaving 51,896 variants in the representation-valid cohort. We used this filtered cohort for both representations and all reported seeds. The filtering rule was applied before prediction and did not depend on labels or predictions. For ClinVar, the finalized audit package supports the reported direct-target, reverse/alias and path-based leakage checks. The ClinVar evaluation isolates the target relation and candidate labels under the stored split protocol while using the fixed observed graph context.

For the PPI benchmarks, we removed known held-out target edges from the representation-learning and evaluation construction according to the stored split artifacts. All methods used the same formal held-out positives and candidate arrays. Direct and reverse target overlap was zero in the audited PPI-family snapshots. Candidate label-0 rows denote unobserved candidate non-edges and are not treated as guaranteed biological negatives.

Disease-similarity retrieval used a candidate universe of 1,615 eligible DOID diseases, with relevance defined by semantic Jaccard similarity of at least 0.10. The ontology-derived relevance target was independent of the direct graph target, while the graph representation itself remained a fixed observed context. Mutation retrieval used 427 eligible diseases, 6,095 positive pairs and 21,846 candidate mutations with locked candidate pools and no test-set model selection. The R1–R4 evaluations used locked candidate arrays shared across methods; direct and reverse target overlap was zero in the audited PPI-family artifacts. The reported leakage controls use these locked candidate arrays and split artifacts.

### 5.11 Held-out protein–protein interaction evaluation

We performed held-out PPI analyses under the split definitions stored with the corresponding evaluation artifacts, including pair-, protein- and sequence-cluster-level separation. For each query protein, candidate partners were ranked with the representation-space score defined by the PPI retrieval pipeline. We used MRR and nDCG@10 for aggregate retrieval evaluation. Sequence-cluster-disjoint evaluation was the primary target-isolated setting under the fixed observed graph context in Table 1. Later panels use a distinct stored PPI contrast or rerun where stated; those results are reported explicitly and are not numerically equated with the Table 1 protocol. For the audited PPI-family snapshots, direct and reverse target overlap was zero under the stored split checks, anchoring the reported target-isolation controls for the evaluated protocols.

### 5.12 Adaptation-strategy comparison

The AMPLIFY experiments compared four adaptation strategies: F0, frozen probe; F1, full fine-tuning; F2, LoRA fine-tuning; and F3, Graph-Residual. F0 leaves the backbone frozen, F1 updates the full AMPLIFY backbone and task head, F2 updates LoRA modules and the task head, and F3 trains the Graph-Residual adapter and task head while keeping the backbone frozen. Within each relational task, all four strategies used the same task definition, candidate construction and evaluation metric; F1 and F2 serve as adaptation-strategy references because their update scopes and trainable parameter counts differ.

### 5.13 Direct KG controls

The Direct KG controls were evaluated on the locked PPI scopes using DistMult, ComplEx and PLM_CONCAT_KG. DistMult and ComplEx learned 64 scalar-channel entity representations from the locked auxiliary and training-visible PPI relations, with explicit reverse relations and destination-type-constrained negative sampling. PLM_CONCAT_KG concatenated the frozen 640-dimensional ESM-2 representation with the 64-dimensional DistMult protein representation and used the locked logistic pair scorer. R1–DirectKG used the sequence-cluster-disjoint seven-candidate protocol, R2–DirectKG used the corresponding 500-candidate protocol, and R4–DirectKG used the H3 sequence-cluster cold-start 5,000-candidate protocol. Each executed comparison used seeds 42, 3,407 and 2,026, fixed final-epoch selection and no test-based model selection. PLM_CONCAT_KG was not run for R4. These Direct KG labels are distinct from the AMPLIFY R1-HARD, R2 and H3 R4 comparisons reported in the main results; their update scopes and parameterisations are documented in Supplementary Section S6.

### 5.14 Task-specific representation interfaces and scoring functions

The downstream interfaces were task-specific, not a single universal classifier. For ClinVar, the mutation/site representation was a 640-dimensional vector passed through LayerNorm, an optional MLP and a binary head. The classifier did not receive an explicit disease vector, WT–MUT delta vector or protein-group feature; protein-group only defined the split.

For protein–protein interaction tasks, we used protein-level embeddings *z_i_* and *z_j_* either directly with cosine similarity or in a pair head with input

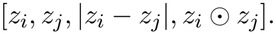

The frozen-probe comparison used cosine similarity. In disease-conditioned interaction retrieval, we formed a disease prototype by averaging its train-visible member-protein representations and compared it with the query/candidate protein representations. This prototype is therefore defined from train-visible members within the observed disease context.

Task43 disease–mutation retrieval used seven audited feature groups: the train-visible disease prototype, WT and MUT sequence-window representations, their delta, the disease–delta product, the absolute disease–MUT difference and host protein graph context. The exact feature order and ranker are given in the mutation-retrieval subsection above. For R3, we combined the disease prototype with pair features and passed them to the listwise ranking head. For R4, the validation-locked global network-completion procedure aggregated the pair score into endpoint percentiles; R4 did not receive a disease vector. All F0–F3 methods used the same pre-locked candidate arrays and scoring definition within each task.

### 5.15 Relational-scope benchmarks

We used four formal relational settings to vary how biological relations must be accessed. R1 evaluates pairwise interaction classification using AUROC under the R1-HARD sequence-cluster-disjoint protocol. R2 evaluates competitive partner ranking under sequence-cluster-disjoint splitting and reports MRR@500 at candidate pool C500. R3 evaluates disease-conditioned relational ranking under S3 sequence-cluster-disjoint splitting using MRR. R4 evaluates network-scale missing-edge recovery under H3 sequence-cluster cold-start splitting using C5000 MRR. The separate R4 macro table averages the H1 edge-disjoint, H2 protein-cold-start and H3 sequence-cluster cold-start protocols for global AP and enrichment. These metrics emphasize different properties of the ranked network and are reported separately.

### 5.16 Global representation correspondence and relation-associated remodelling

For protein *i*, we quantified correspondence between the original embedding *s_i_* and adapted embedding *z_i_* using self cosine,

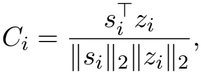

We evaluated global pairwise correspondence on the M8 locked sample of 1,000,000 unique unordered non-self protein pairs. We computed Pearson and Spearman correlations between sequence-space and Graph-Residual-space pairwise cosine similarities. We computed linear CKA from centred embedding matrices and orthogonal Procrustes similarity after the stated orthogonal alignment. Both are descriptive measures of global correspondence.

For a protein pair (*i, j*), we evaluated relation-associated remodelling using

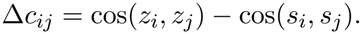

We compared the distribution of Δ*c_ij_* for curated PPI pairs with matched unobserved control pairs. We defined the query-level paired effect as the curated-PPI change minus the matched-control change. The reported mean and 95% confidence interval use the imported M6 F5 query/source-anchor bootstrap with 597 anchors, 1,435 true/control pair rows, *B* = 5,000 and seed 3,407. These controls are unobserved candidates, not guaranteed biological negatives.

For local representation retention, we computed the exact kNN overlap for each protein as

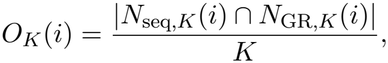

for *K* = 10, 25, 50 and 100.

For Fig. 5f, we defined the pre-prediction consensus score for a query pair (*a, b*) as

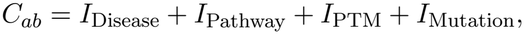

where each indicator records binary direct shared-family support and therefore *C_ab_ ∈ {*0, 1, 2, 3, 4*}*. The score was computed from graph metadata before the downstream prediction outcome was examined. The R1 PPI-pair gain was 1*/r*_GR_ *−* 1*/r*_F0_; the R4 network-completion gain was RR_GR_ *−* RR_F0_.

The archived degree-preserving random-stub-overlap null retained the observed anchor and candidate degree for each relation family and the family-wide context cardinality. For family *f*, with degrees *d_a_^f^*, *d_b_^f^* and context cardinality *N_f_*, we sampled a null shared-support indicator as

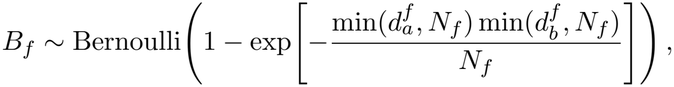

and summed the four sampled indicators before calculating Spearman correlation with the unchanged gain vector. The archived generator used 1,000 null replicates per plotted task and numpy.random.default_rng(20260810+800), resolved to seed 20,261,610. The reported null intervals are the empirical 2.5th and 97.5th percentiles of the stored R1 and R4 distributions.

### 5.17 Local neighbourhood remodelling and rank migration analysis

We performed local neighbourhood analyses in the original high-dimensional representation space. For each query protein *q*, we denote the top-*K* neighbour set under representation *x* by

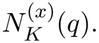

We computed PPI enrichment at *K* = 10, 25, 50 and 100 using the formal scale-level enrichment definition. The sequence and Graph-Residual representations used the same query cohort and held-out interaction set. At the locked *K* = 50 operating point, the held-out partner ranks *r*_seq_(*q*) and *r*_GR_(*q*) were aligned on the common candidate universe. We visualised rank migration on the log-rank scale and defined the partner-rank improvement used for panels 6e and 6f as

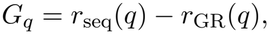

so that *G_q_ >* 0 denotes improved retrieval, *G_q_* = 0 denotes no rank change and *G_q_ <* 0 denotes worsened retrieval. Exact rank equality is distinct from the locked *K* = 50 hit-count outcome classification.

We defined neighbourhood turnover at *K* = 50 as

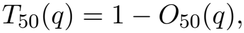

the fraction of top-50 neighbours replaced. The turnover–utility association was the Spearman correlation between *T*_50_(*q*) and *G_q_* across the aligned 597 queries, using *B* = 5,000 query-level bootstrap replicates with seed 3,407. This association was descriptive and used the fixed *K* = 50 operating point; it was not used for model, checkpoint or endpoint selection.

We defined the retrieval-difficulty strata in Fig. 6e solely from the baseline sequence rank before examining Graph-Residual outcomes, using the locked cutoffs *q*_1_ = 4149 and *q*_2_ = 7580.333333. We selected no post-hoc thresholds from Graph-Residual performance.

### 5.18 Task-dependent relational utility analysis

To compare relational settings with different native metrics, the relational-scope map uses within-setting normalization to the frozen AMPLIFY baseline:

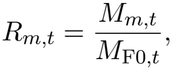

where *M_m,t_* is the primary metric for strategy *m* in task *t*. We use this normalization only to display relative performance within each setting; raw values from different metrics are not treated as directly commensurate.

We evaluated candidate-pool scaling under the sequence-cluster-disjoint R2 protocol with candidate-set sizes 7, 20, 50, 100 and 500. The task construction was the same for F0–F3 at each pool size. For network-enrichment scaling, we used the stored H1–H3 macro ranked-edge outputs to compute the reported Enrichment@100, @500, @1000 and @5000 points in Fig. 7c. Enrichment@100 is a descriptive operating point rather than a prespecified primary endpoint, and Enrichment@1000 is reported separately. The final R4 comparison reports global average precision and enrichment separately because the measures emphasize global reconstruction quality and concentration of curated held-out relations at the top of the ranked list, respectively.

### 5.19 Downstream evaluation and information-access controls

To evaluate transfer across heterogeneous biological tasks, we used the task definitions, candidate spaces and split protocols specified for each downstream resource. Graph-Residual and each comparator were evaluated on the same protein universe and task-specific test units within a given analysis. The corresponding data sources, implementation details, split audits and summary tables are provided in Supplementary Sections S1–S6 and S9–S10.

#### Protein–protein interaction retrieval

We evaluated the seven-candidate retrieval task with one observed positive and six unlabeled candidates for each query. The benchmark contained 1,435 queries and was scored by mean reciprocal rank (MRR) and nDCG@10. The feature-generated extension formed residual context from sequence-derived features and observed interaction neighbourhoods, with the complete split audit and neighbourhood statistics reported in Supplementary Section S13.

#### ClinVar variant-effect classification

We used the retrospective matched ClinVar extension on the common-valid set of 63,942 variants, comprising 20,970 training variants, 5,772 validation variants and 37,200 test variants. The comparison included ESM-2, PTM-Mamba, SaProt, KeAP and Graph-Residual under the same protein-identity-grouped split. AUROC, AUPRC and MCC were summarized across the matched test set, and paired intervals were obtained from 5,000 valid protein-identity-clustered bootstrap resamples. This extension reuses the locked ClinVar source contract and is reported as a matched downstream evaluation.

#### Reactome pathway membership

We evaluated 22 pathway labels using target-edge-masked representation training. The target pathway edges were removed before the HGT and Graph-Residual representations were retrained for the validation and test analyses, while the sequence-only baselines used the same task splits. Macro-AUPRC was used as the primary summary, with micro-AUPRC reported as a complementary aggregate measure. The complete label construction and edge-masking audit are provided in Supplementary Sections S3–S6.

#### Protein–disease association prediction

We used curated direct associations from Open Targets Platform 26.06 for 5,258 common-valid proteins and 12 labels, with 790 proteins in the test set. Target association edges were masked before representation retraining, and the post-mask validation and test audits recorded zero retained target edges. A zero label denotes the absence of a qualifying curated direct association under the locked source contract. Macro-AUPRC and micro-AUPRC were evaluated with 5,000 valid bootstrap resamples, as detailed in Supplementary Section S10.

Together, these protocols provide task-aligned evidence for residual adaptation: sequence-derived representations remain the foundation, while observed relational context is introduced through a controlled residual matched to the target prediction setting.

### 5.20 Statistical analysis and reproducibility

When multiple random seeds were available, individual seed results were retained and summary statistics were computed using the protocol associated with the corresponding experiment. Query-level paired comparisons used paired resampling where supported by the stored analysis artifacts. Bootstrap confidence intervals reported in the main figures used the finalized bootstrap outputs; analyses explicitly labelled with *B* = 2,000 used 2,000 bootstrap replicates. Where multiple formal comparisons were tested simultaneously, the Holm procedure was used as specified in the corresponding analysis [59, 60, 61]. Standard deviations across seeds and bootstrap confidence intervals represent different sources of uncertainty and are not used interchangeably.

All plots in the final analysis workflow were generated from Python scripts using the stored evaluation artifacts. No values were inferred from rendered figures. Split definitions, query sets and candidate pools were held fixed within each comparison so that representation or adaptation strategy was the quantity being varied.

## Author contributions

H.Z. developed and implemented the Graph-Residual model. H.Z. and Y.H. conceived and refined the study, including the selection of downstream tasks. Z.L. provided chemistry-focused guidance on the heterogeneous graph and its biological interpretation. C.Y. identified, collected, curated, cleaned and analysed the data. T.L. provided overall supervision and guidance for the project.

## Data availability

The processed data package, split artifacts, benchmark tables and analysis records used in this study are available through the GraphResidual-data repository on Hugging Face. The package contains the data products required to reproduce the reported evaluations. Original biological resources, including ClinVar, UniProt, Reactome, Disease Ontology, curated PTM resources, Open Targets and BioGRID, remain available through their respective source repositories and portals; source records and access details are listed in Supplementary Section S1.

## 5.21 Code and model availability

The implementation, training configurations, evaluation scripts and figure reproduction utilities are available in the [Graph-Residual GitHub repository](https://github.com/zhang-chris0320/GraphResidual). Pretrained checkpoints are available at:

- ESM-2: ESM2-GraphResidual-v2;
- AMPLIFY-120M: AMPLIFY-120M-GraphResidual-v1.

## References

[1] Zeming Lin, Halil Akin, Roshan Rao, Brian Hie, Zhongkai Zhu, Wenting Lu, Nikita Smetanin, Robert Verkuil, Ori Kabeli, Yaniv Shmueli, Allan dos Santos Costa, Maryam Fazel-Zarandi, Tom Sercu, Salvatore Candido, and Alexander Rives. Evolutionary-scale prediction of atomic-level protein structure with a language model. Science, 379(6637):1123–1130, 2023.

[2] Ahmed Elnaggar, Michael Heinzinger, Christian Dallago, Ghalia Rehawi, Yu Wang, Llion Jones, Tom Gibbs, Tamas Feher, Christoph Angerer, Martin Steinegger, Debsindhu Bhowmik, and Burkhard Rost. Prottrans: Toward understanding the language of life through self-supervised learning. IEEE Transactions on Pattern Analysis and Machine Intelligence, 44(10):7112–7127, 2022.

[3] Alexander Rives, Joshua Meier, Tom Sercu, Siddharth Goyal, Zeming Lin, Jason Liu, Demi Guo, Myle Ott, C. Lawrence Zitnick, Jerry Ma, and Rob Fergus. Biological structure and function emerge from scaling unsupervised learning to 250 million protein sequences. Proceedings of the National Academy of Sciences, 118(15), 2021.

[4] Michael Heinzinger, Ahmed Elnaggar, Yu Wang, Christian Dallago, Dmitrii Nechaev, Florian Matthes, and Burkhard Rost. Modeling aspects of the language of life through transfer-learning protein sequences. BMC Bioinformatics, 20(1), 2019.

[5] Dan Ofer, Nadav Brandes, and Michal Linial. The language of proteins: Nlp, machine learning and protein sequences. Computational and Structural Biotechnology Journal, 19:1750–1758, 2021.

[6] Ethan C. Alley, Grigory Khimulya, Surojit Biswas, Mohammed AlQuraishi, and George M. Church. Unified rational protein engineering with sequence-based deep representation learning. Nature Methods, 16(12):1315–1322, 2019.

[7] Nadav Brandes, Dan Ofer, Yam Peleg, Nadav Rappoport, and Michal Linial. Proteinbert: a universal deep-learning model of protein sequence and function. Bioinformatics, 38(8):2102–2110, 2022.

[8] Joshua Meier, Roshan Rao, Robert Verkuil, Jason Liu, Tom Sercu, and Alex Rives. Language models enable zero-shot prediction of the effects of mutations on protein function. In Advances in Neural Information Processing Systems, volume 34, pages 29287–29303, 2021.

[9] Nadav Brandes, Grant Goldman, Charlotte H. Wang, Chun Jimmie Ye, and Vasilis Ntra-nos. Genome-wide prediction of disease variant effects with a deep protein language model. Nature Genetics, 55(9):1512–1522, 2023.

[10] Jun Cheng, Guido Novati, Joshua Pan, Clare Bycroft, Akvile Zemgulyte, Taylor Applebaum, Alexander Pritzel, Lai Hong Wong, Michal Zielinski, Tobias Sargeant, Rosalia G. Schneider, Andrew W. Senior, John Jumper, Demis Hassabis, Pushmeet Kohli, and Ziga Avsec. Accurate proteome-wide missense variant effect prediction with alphamissense. Science, 381(6664):eadg7492, 2023.

[11] Umberto Lupo, Damiano Sgarbossa, and Anne-Florence Bitbol. Protein language models trained on multiple sequence alignments learn phylogenetic relationships. Nature Communications, 13(1):6298, 2022.

[12] Jin Su, Chenchen Han, Yuyang Zhou, Junjie Shan, Xibin Zhou, and Fajie Yuan. Saprot: Protein language modeling with structure-aware vocabulary. bioRxiv, 2023.

[13] Maxwell L. Bileschi, David Belanger, Drew H. Bryant, Theo Sanderson, Brandon Carter, D. Sculley, Alex Bateman, Mark A. DePristo, and Lucy J. Colwell. Using deep learning to annotate the protein universe. Nature Biotechnology, 40(6):932–937, 2022.

[14] Xiao Wang, Houye Ji, Chuan Shi, Bai Wang, Yanfang Ye, Peng Cui, and Philip S. Yu. Heterogeneous graph attention network. In Proceedings of the World Wide Web Conference, pages 2022–2032, 2019.

[15] Ziniu Hu, Yuxiao Dong, Kuansan Wang, and Yizhou Sun. Heterogeneous graph transformer. pages 2704–2710, 2020.

[16] Michael Schlichtkrull, Thomas N. Kipf, Peter Bloem, Rianne van den Berg, Ivan Titov, and Max Welling. Modeling relational data with graph convolutional networks. Lecture Notes in Computer Science, pages 593–607, 2018.

[17] Marinka Zitnik, Monica Agrawal, and Jure Leskovec. Modeling polypharmacy side effects with graph convolutional networks. Bioinformatics, 34(13):i457–i466, 2018.

[18] Daniel Scott Himmelstein, Antoine Lizee, Christine Hessler, Leo Brueggeman, Sabrina L. Chen, Dexter Hadley, Ari Green, Pouya Khankhanian, and Sergio E. Baranzini. Systematic integration of biomedical knowledge prioritizes drugs for repurposing. eLife, 6:e26726, 2017.

[19] Payal Chandak, Kexin Huang, and Marinka Zitnik. Building a knowledge graph to enable precision medicine. Scientific Data, 10(1):67, 2023.

[20] Dan Liu, Francesca Young, Kieran D. Lamb, Adalberto Claudio Quiros, Alexandrina Pancheva, Crispin J. Miller, Craig Macdonald, David L. Robertson, and Ke Yuan. Plminteract: extending protein language models to predict protein-protein interactions. Nature Communications, 16(1):9012, 2025.

[21] Yahui Long, Min Wu, Yong Liu, Yuan Fang, Chee Keong Kwoh, Jinmiao Chen, Jiawei Luo, and Xiaoli Li. Pre-training graph neural networks for link prediction in biomedical networks. Bioinformatics, 38(8):2254–2262, 2022.

[22] Xiang Yue, Zhen Wang, Jingong Huang, Srinivasan Parthasarathy, Soheil Moosavinasab, Yungui Huang, Simon M. Lin, Wen Zhang, Ping Zhang, and Huan Sun. Graph embedding on biomedical networks: methods, applications and evaluations. Bioinformatics, 36(4):1241–1251, 2020.

[23] Junwei Hu, Michael Bewong, Selasi Kwashie, Wen Zhang, Hong-Yu Zhang, and Zaiwen Feng. Heterogeneous graph neural networks for link prediction in biomedical networks. Bioinformatics Advances, 5(1):vbaf187, 2024.

[24] Albert-Laszlo Barabasi, Natali Gulbahce, and Joseph Loscalzo. Network medicine: a network-based approach to human disease. Nature Reviews Genetics, 12(1):56–68, 2011.

[25] Quentin Fournier, Robert M. Vernon, Almer van der Sloot, Benjamin Schulz, Sarath Chandar, and Christopher James Langmead. Protein language models: Is scaling necessary? bioRxiv, 2024. Preprint; describes the AMPLIFY protein language model.

[26] Ali Madani, Ben Krause, Eric R. Greene, Subu Subramanian, Benjamin P. Mohr, James M. Holton, Jose Luis Olmos, Caiming Xiong, Zachary Z. Sun, Richard Socher, James S. Fraser, and Nikhil Naik. Large language models generate functional protein sequences across diverse families. Nature Biotechnology, 41(8):1099–1106, 2023.

[27] Noelia Ferruz, Steffen Schmidt, and Birte Höcker. Protgpt2 is a deep unsupervised language model for protein design. Nature Communications, 13(1), 2022.

[28] Jonathan Frazer, Pascal Notin, Mafalda Dias, Aidan Gomez, Joseph K. Min, Kelly Brock, Yarin Gal, and Debora S. Marks. Disease variant prediction with deep generative models of evolutionary data. Nature, 599(7883):91–95, 2021.

[29] Somaye Hashemifar, Behnam Neyshabur, Aly A Khan, and Jinbo Xu. Predicting protein–protein interactions through sequence-based deep learning. Bioinformatics, 34(17):i802–i810, 2018.

[30] Pascal Notin, Mafalda Dias, Jonathan Frazer, Javier Marchena-Hurtado, Aidan N. Gomez, Debora S. Marks, and Yarin Gal. Tranception: Protein fitness prediction with autoregressive transformers and inference-time retrieval. In Proceedings of the 39th International Conference on Machine Learning, volume 162, pages 16990–17017, 2022.

[31] Jung-Eun Shin, Adam J. Riesselman, Aaron W. Kollasch, Conor McMahon, Elana Simon, Chris Sander, Aashish Manglik, Andrew C. Kruse, and Debora S. Marks. Protein design and variant prediction using autoregressive generative models. Nature Communications, 12(1):2403, 2021.

[32] Muhao Chen, Chelsea J.-T. Ju, Guangyu Zhou, Xuelu Chen, Tianran Zhang, Kai-Wei Chang, Carlo Zaniolo, and Wei Wang. Multifaceted protein–protein interaction prediction based on siamese residual rcnn. Bioinformatics, 35(14):i305–i314, 2019.

[33] Samuel Sledzieski, Rohit Singh, Lenore Cowen, and Bonnie Berger. D-script translates genome to phenome with sequence-based, structure-aware, genome-scale predictions of protein–protein interactions. Cell Systems, 12(10):969–982.e6, 2021.

[34] Joseph Szymborski and Amin Emad. Rapppid: towards generalizable protein interaction prediction with awd-lstm twin networks. Bioinformatics, 38(16):3958–3967, 2022.

[35] Rohit Singh, Kapil Devkota, Samuel Sledzieski, Bonnie Berger, and Lenore Cowen. Topsyturvy: integrating a global view into sequence-based ppi prediction. Bioinformatics, 38(Supplement 1):i264–i272, 2022.

[36] Edward J. Hu, Yelong Shen, Phillip Wallis, Zeyuan Allen-Zhu, Yuanzhi Li, Shean Wang, Lu Wang, and Weizhu Chen. Lora: Low-rank adaptation of large language models. arXiv preprint arXiv:2106.09685, 2021.

[37] Antoine Bordes, Nicolas Usunier, Alberto Garcia-Duran, Jason Weston, and Oksana Yakhnenko. Translating embeddings for modeling multi-relational data. In Advances in Neural Information Processing Systems, volume 26, pages 2787–2795, 2013.

[38] Bishan Yang, Wen-tau Yih, Xiaodong He, Jianfeng Gao, and Li Deng. Embedding entities and relations for learning and inference in knowledge bases. In International Conference on Learning Representations, 2015.

[39] Théo Trouillon, Johannes Welbl, Sebastian Riedel, Éric Gaussier, and Guillaume Bouchard. Complex embeddings for simple link prediction. In Proceedings of the 33rd International Conference on Machine Learning, volume 48, pages 2071–2080, 2016.

[40] Tim Dettmers, Pasquale Minervini, Pontus Stenetorp, and Sebastian Riedel. Convolutional 2d knowledge graph embeddings. Proceedings of the AAAI Conference on Artificial Intelligence, 32(1), 2018.

[41] Melissa J. Landrum, Jennifer M. Lee, Mark Benson, Garth R. Brown, Chen Chao, Shanmuga Chitipiralla, Baoshan Gu, Jennifer Hart, Douglas Hoffman, Wonhee Jang, Karen Karapetyan, Kenneth Katz, Chunlei Liu, Zenith Maddipatla, Adriana Malheiro, Kurt McDaniel, Michael Ovetsky, George Riley, George Zhou, J. Bradley Holmes, Brandi L. Kattman, and Donna R. Maglott. Clinvar: improving access to variant interpretations and supporting evidence. Nucleic Acids Research, 46(D1):D1062–D1067, 2018.

[42] UniProt Consortium. Uniprot: the universal protein knowledgebase in 2023. Nucleic Acids Research, 51(D1):D523–D531, 2023. PubMed record lists the UniProt Consortium and its collaborators.

[43] Marc Gillespie, Bijay Jassal, Ralf Stephan, Marija Milacic, Karen Rothfels, Andrea Senff-Ribeiro, Johannes Griss, Cristoffer Sevilla, Lisa Matthews, Chuqiao Gong, Chuan Deng, Thawfeek Varusai, Eliot Ragueneau, Yusra Haider, Bruce May, Veronica Shamovsky, Joel Weiser, Timothy Brunson, Nasim Sanati, Liam Beckman, Xiang Shao, Antonio Fabregat, Konstantinos Sidiropoulos, Julieth Murillo, Guilherme Viteri, Justin Cook, Solomon Shorser, Gary Bader, Emek Demir, Chris Sander, Robin Haw, Guanming Wu, Lincoln Stein, Henning Hermjakob, and Peter D’Eustachio. The reactome pathway knowledgebase 2022. Nucleic Acids Research, 50(D1):D687–D692, 2022.

[44] Bijay Jassal, Lisa Matthews, Guilherme Viteri, Chuqiao Gong, Pascual Lorente, Antonio Fabregat, Konstantinos Sidiropoulos, Justin Cook, Marc Gillespie, Robin Haw, Fred Loney, Bruce May, Marija Milacic, Karen Rothfels, Cristoffer Sevilla, Veronica Shamovsky, Solomon Shorser, Thawfeek Varusai, Joel Weiser, Guanming Wu, Lincoln Stein, Henning Hermjakob, and Peter D’Eustachio. The reactome pathway knowledgebase. Nucleic Acids Research, 2019.

[45] Lynn M. Schriml, Elvira Mitraka, James Munro, Becky Tauber, Mike Schor, Lance Nickle, Victor Felix, Linda Jeng, Cynthia Bearer, Richard Lichenstein, Katharine Bisordi, Nicole Campion, Brooke Hyman, David Kurland, Connor Patrick Oates, Siobhan Kibbey, Poorna Sreekumar, Chris Le, Michelle Giglio, and Carol Greene. Human disease ontology 2018 update: classification, content and workflow expansion. Nucleic Acids Research, 47(D1):D955–D962, 2019.

[46] Lynn M Schriml, James B Munro, Mike Schor, Dustin Olley, Carrie McCracken, Victor Felix, J Allen Baron, Rebecca Jackson, Susan M Bello, Cynthia Bearer, Richard Lichenstein, Katharine Bisordi, Nicole Campion Dialo, Michelle Giglio, and Carol Greene. The human disease ontology 2022 update. Nucleic Acids Research, 50(D1):D1255–D1261, 2022.

[47] Hongzhan Huang, Cecilia N. Arighi, Karen E. Ross, Jia Ren, Gang Li, Sheng-Chih Chen, Qinghua Wang, Julie Cowart, K. Vijay-Shanker, and Cathy H. Wu. iptmnet: an integrated resource for protein post-translational modification network discovery. Nucleic Acids Research, 46(D1):D542–D550, 2018.

[48] Peter V. Hornbeck, Jon M. Kornhauser, Sasha Tkachev, Bin Zhang, Elzbieta Skrzypek, Beth Murray, Vaughan Latham, and Michael Sullivan. Phosphositeplus: a comprehensive resource for investigating the structure and function of experimentally determined posttranslational modifications in man and mouse. Nucleic Acids Research, 40(D1):D261–D270, 2012.

[49] Typhaine Paysan-Lafosse, Matthias Blum, Sara Chuguransky, Tiago Grego, Beatriz Lázaro Pinto, Gustavo A Salazar, Maxwell L Bileschi, Peer Bork, Alan Bridge, Lucy Colwell, Julian Gough, Daniel H Haft, Ivica Letunić, Aron Marchler-Bauer, Huaiyu Mi, Darren A Natale, Christine A Orengo, Arun P Pandurangan, Catherine Rivoire, Christian J A Sigrist, Ian Sillitoe, Narmada Thanki, Paul D Thomas, Silvio C E Tosatto, Cathy H Wu, and Alex Bateman. Interpro in 2022. Nucleic Acids Research, 51(D1):D418–D427, 2023.

[50] Janet Piñero, Juan Manuel Ramírez-Anguita, Josep Saüch-Pitarch, Francesco Ronzano, Emilio Centeno, Ferran Sanz, and Laura I Furlong. The disgenet knowledge platform for disease genomics: 2019 update. Nucleic Acids Research, 2019.

[51] Sorin Avram, Cristian G Bologa, Jayme Holmes, Giovanni Bocci, Thomas B Wilson, DacTrung Nguyen, Ramona Curpan, Liliana Halip, Alina Bora, Jeremy J Yang, Jeffrey Knockel, Suman Sirimulla, Oleg Ursu, and Tudor I Oprea. Drugcentral 2021 supports drug discovery and repositioning. Nucleic Acids Research, 49(D1):D1160–D1169, 2021.

[52] David Ochoa, Andrew Hercules, Miguel Carmona, Daniel Suveges, Jarrod Baker, Cinzia Malangone, Irene Lopez, Alfredo Miranda, Carlos Cruz-Castillo, Luca Fumis, Manuel Bernal-Llinares, Kirill Tsukanov, Helena Cornu, Konstantinos Tsirigos, Olesya Razuvayevskaya, Annalisa Buniello, Jeremy Schwartzentruber, Mohd Karim, Bruno Ariano, Ricardo Esteban Martinez Osorio, Javier Ferrer, Xiangyu Ge, Sandra Machlitt-Northen, Asier Gonzalez-Uriarte, Shyamasree Saha, Santosh Tirunagari, Chintan Mehta, Juan María Roldán-Romero, Stuart Horswell, Sarah Young, Maya Ghoussaini, David G Hulcoop, Ian Dunham, and Ellen M McDonagh. The next-generation open targets platform: reimagined, redesigned, rebuilt. Nucleic Acids Research, 51(D1):D1353–D1359, 2023.

[53] H. M. Berman. The protein data bank. Nucleic Acids Research, 28(1):235–242, 2000.

[54] John Jumper, Richard Evans, Alexander Pritzel, Tim Green, Michael Figurnov, Olaf Ronneberger, Kathryn Tunyasuvunakool, Russ Bates, Augustin Žídek, Anna Potapenko, Alex Bridgland, Clemens Meyer, Simon A. A. Kohl, Andrew J. Ballard, Andrew Cowie, Bernardino Romera-Paredes, Stanislav Nikolov, Rishub Jain, Jonas Adler, Trevor Back, Stig Petersen, David Reiman, Ellen Clancy, Michal Zielinski, Martin Steinegger, Michalina Pacholska, Tamas Berghammer, Sebastian Bodenstein, David Silver, Oriol Vinyals, Andrew W. Senior, Koray Kavukcuoglu, Pushmeet Kohli, and Demis Hassabis. Highly accurate protein structure prediction with alphafold. Nature, 596(7873):583–589, 2021.

[55] Thomas N. Kipf and Max Welling. Semi-supervised classification with graph convolutional networks. In International Conference on Learning Representations, 2017.

[56] William L. Hamilton, Rex Ying, and Jure Leskovec. Inductive representation learning on large graphs. In Advances in Neural Information Processing Systems, volume 30, pages 1024–1034, 2017.

[57] Petar Veličković, Guillem Cucurull, Arantxa Casanova, Adriana Romero, Pietro Liò, and Yoshua Bengio. Graph attention networks. In International Conference on Learning Representations, 2018.

[58] Neil Houlsby, Andrei Giurgiu, Stanislaw Jastrzebski, Bruna Morrone, Quentin de Laroussilhe, Andrea Gesmundo, Mona Attarian, and Sylvain Gelly. Parameter-efficient transfer learning for nlp. In Proceedings of the 36th International Conference on Machine Learning, volume 97, pages 2790–2799, 2019.

[59] J A Hanley and B J McNeil. The meaning and use of the area under a receiver operating characteristic (roc) curve. Radiology, 143(1):29–36, 1982.

[60] Yoav Benjamini and Yosef Hochberg. Controlling the false discovery rate: A practical and powerful approach to multiple testing. Journal of the Royal Statistical Society Series B: Statistical Methodology, 57(1):289–300, 1995.

[61] Peter H. Schönemann. A generalized solution of the orthogonal procrustes problem. Psychometrika, 31(1):1–10, 1966.

[62] C. Stark. Biogrid: a general repository for interaction datasets. Nucleic Acids Research, 34(90001):D535–D539, 2006.

[63] Andrew G. Winter, Jan Wildenhain, and Mike Tyers. Biogrid rest service, biogridplugin2 and biogrid webgraph: new tools for access to interaction data at biogrid. Bioinformatics, 27(7):1043–1044, 2011.

[64] Andrew Chatr-aryamontri, Bobby-Joe Breitkreutz, Rose Oughtred, Lorrie Boucher, Sven Heinicke, Daici Chen, Chris Stark, Ashton Breitkreutz, Nadine Kolas, Lara O’Donnell, Teresa Reguly, Julie Nixon, Lindsay Ramage, Andrew Winter, Adnane Sellam, Christie Chang, Jodi Hirschman, Chandra Theesfeld, Jennifer Rust, Michael S. Livstone, Kara Dolinski, and Mike Tyers. The biogrid interaction database: 2015 update. Nucleic Acids Research, 43(D1):D470–D478, 2015.

[65] Damian Szklarczyk, Rebecca Kirsch, Mikaela Koutrouli, Katerina Nastou, Farrokh Mehryary, Radja Hachilif, Annika L Gable, Tao Fang, Nadezhda T Doncheva, Sampo Pyysalo, Peer Bork, Lars J Jensen, and Christian von Mering. The string database in 2023: protein–protein association networks and functional enrichment analyses for any sequenced genome of interest. Nucleic Acids Research, 51(D1):D638–D646, 2023.

[66] Adam J. Riesselman, John B. Ingraham, and Debora S. Marks. Deep generative models of genetic variation capture mutation effects. In Proceedings of the 35th International Conference on Machine Learning, volume 80, pages 5316–5325, 2018.

[67] Jonas Pfeiffer, Andreas Rücklé, Clifton Poth, Aishwarya Kamath, Ivan Vulić, Sebastian Ruder, Kyunghyun Cho, and Iryna Gurevych. Adapterhub: A framework for adapting transformers. In Proceedings of the 2020 Conference on Empirical Methods in Natural Language Processing: System Demonstrations, pages 46–54, 2020.

